# Statistical receptive fields in the auditory system

**DOI:** 10.64898/2026.11.27.769761

**Authors:** Richard McWalter, Josh H. McDermott

## Abstract

Many aspects of perception involve statistics that summarize information over time. Such statistics must be computed over some temporal extent. To probe for receptive fields that might constrain this temporal extent, we measured discrimination of auditory summary statistics for different stimulus durations. Regardless of the statistic being discriminated, performance improved with duration but then approached an asymptote, suggestive of obligatory limits on the extent of integration. However, the duration at which the asymptote occurred was different for different statistics, ranging from hundreds of milliseconds to as long as several seconds. A model incorporating statistic-specific integration windows replicated human discrimination performance on natural textures, including the apparent longer integration of less stationary signals compared to more stationary signals. The results suggest a spectrum of statistical receptive fields within the auditory system and show that they can account for complex integration behavior with natural sensory signals.

## Introduction

Statistical summaries of sensory data are implicated in many aspects of perception. Humans can readily judge the mean pitch of a melody (1), the mean duration of a series of sounds (2), or the average quality of a person’s voice (3). When we see visual motion, our percept represents a temporal average over local motion measurements (4, 5). And when we recognize sound textures produced by rain, or fire, or a swarm of insects, we are recognizing their time-averaged statistical properties (6).

Statistics must be estimated from data samples. For statistics of time series, this estimation can be viewed as a form of integration over time, in which an average or some other operation is computed from samples at different timepoints. The evident role of statistics in perception (1–6) implicates such integration, but the underlying mechanisms are not well understood.

Temporal integration is typically conceived as the result of temporal “receptive fields” that pool information within a window (7, 8), analogous to how spatial receptive fields pool information over part of space. In the auditory system, for instance, temporal receptive fields increase in duration across hierarchical stages from the cochlea (9) to the midbrain (10) and cortex (11–13), detecting features of progressively longer extent. Whether statistical estimates are the product of similarly delimited windows remains unclear. For instance, averages could in principle occur over arbitrarily long periods covering the entirety of a stimulus, as this would produce optimal statistic estimates for a stationary signal.

Sound texture is an appealing domain in which to investigate statistics because statistical representations appear to provide a relatively complete account of what people hear. Textures are sounds produced by many similar events, as are common in natural scenes (Figure 1a). Evidence that texture perception is mediated by time-averaged statistics comes from four types of findings. First, natural-sounding textures can be synthesized from time-averaged statistics measured from simulated peripheral auditory representations (14–16). Second, texture excerpts with similar time-averaged statistics are difficult for humans to distinguish even when they are composed of distinct local details (6, 17, 18). Third, natural textures can be classified using statistics of responses empirically measured from the mammalian auditory system (19). Fourth, human listeners hear textures to continue when interrupted by masking noise, even though the only thing that could be extrapolated into the noise are the statistical properties of the texture (20).

**Figure 1.**
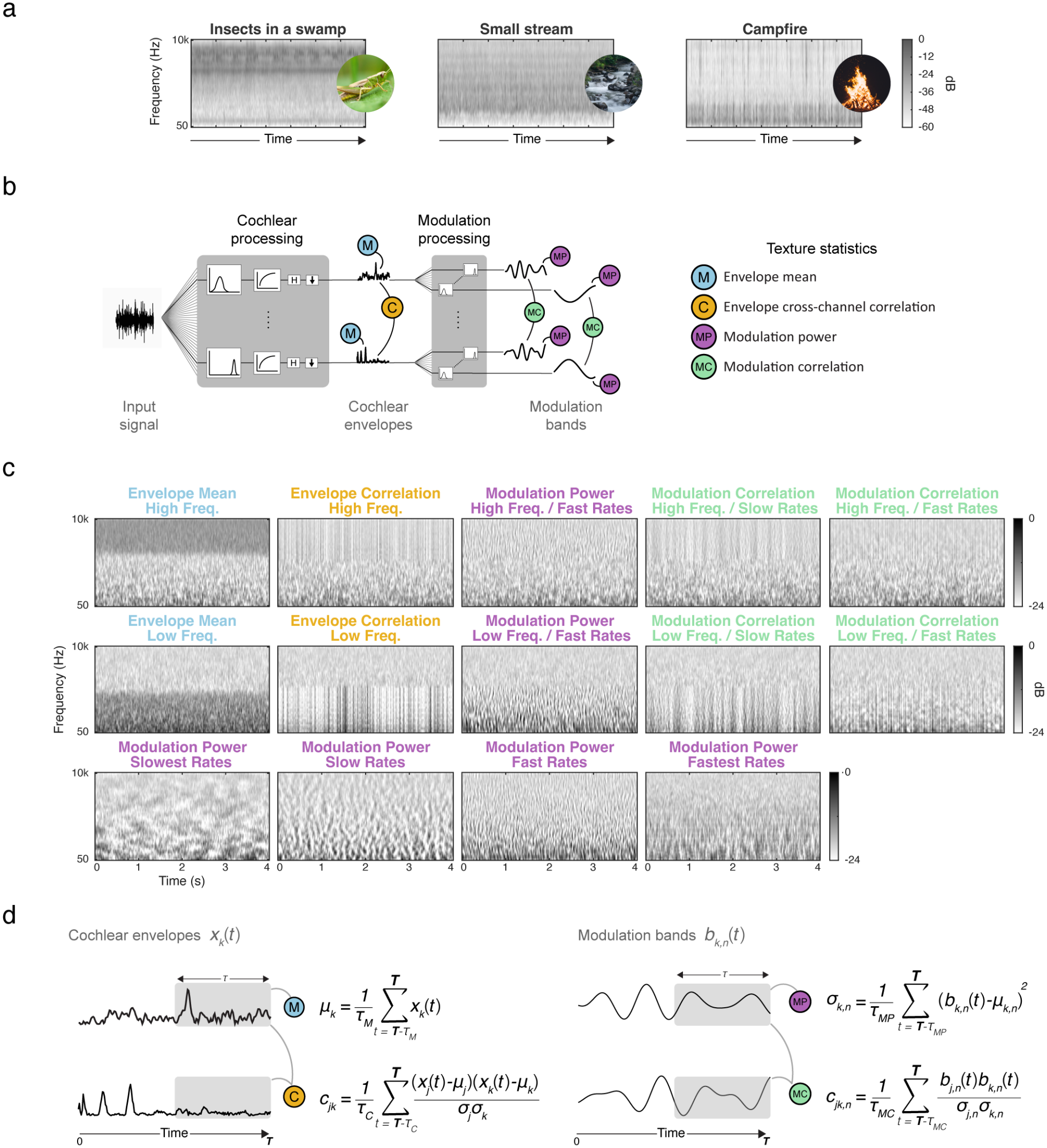
Summary statistics for sound texture. **a)** Cochleagrams of three sound textures: recordings of insects in a swamp, small stream and campfire. The cochleagrams show 7s excerpts. Sound properties remain relatively constant over the duration of each signal, which is a signature of sound texture. The cochleagram is similar to a spectrogram, but depicts the output of a simulation of the cochlea. Different positions on the y-axis plot the response of different bandpass filters corresponding to different places on the cochlea that are tuned to different frequencies. **b)** Auditory texture model. Statistics are measured from an auditory model capturing the tuning properties of the peripheral and subcortical auditory system. The texture statistics measured from this model include the envelope mean, pairwise correlations between envelopes of different frequency channels, power measured from different modulation bands, and pairwise correlation of modulation rates across frequency channels. **c)** Cochleagrams of textures synthesized to have high values in one of the 14 sound texture statistics classes manipulated in Experiment 1. Note how each statistic class captures a different sound property. For instance, the envelope mean captures the power at different frequencies (note that the cochleagram is darker in the manipulated frequency range). By contrast, high values of the modulation power statistic cause amplitude fluctuations at the manipulated rate. High values of the correlation statistic instead produce vertical streaks, because the envelopes of different frequency channels fluctuate in the same way. **d)** Texture statistics are averages over time of functions of peripheral auditory representations, either cochlear subband envelopes, denoted by *x*_*k*_(*t*), where *k* indexes the cochlear channel, or modulation bands *b*_*k,n*_(*t*), where *n* indexes the modulation channel. The statistics are averaged over a time window of duration τ. See methods section for more detail.

Texture perception shows some signatures of the obligatory integration that one might expect from a receptive-field-like mechanism. For instance, texture judgments incorporate the stimulus history, but only within a temporal neighborhood of a few seconds (21, 22). In principle, such findings could be explained by a single averaging mechanism shared across all statistics that operates over a few seconds. However, the statistics implicated in texture perception vary considerably (Figure 1b&c). Although all can be expressed as time-averages (Figure 1d), the type of sensory measurement that is averaged is different for different statistics. In the most commonly used texture model (15) these measurements range from energy within a frequency channel to amplitude fluctuations at particular rates to products of these fluctuations in different channels (Figure 1b-d). Such measurements presumably have distinct neural substrates and might have distinct associated temporal receptive fields.

There are also reasons to doubt that fixed receptive fields would be a good description of statistical estimation. In particular, texture perception has previously shown some signs of being adapted to stimulus variability: highly variable textures, such as the sound of waves, appear to be averaged over longer extents than less variable textures such as the sound of rain (22, 23). This could indicate a single central averaging mechanism that senses stimulus variability and adjusts integration to achieve some criterion level of stability, perhaps analogous to visual receptive fields that are more elongated in time at low contrast (24–27).

To explore these ideas, we estimated temporal integration limits for particular classes of statistics by asking listeners to discriminate textures varying in that statistic. For all statistics we tested, performance improved with duration, but only up to a point, consistent with temporal limits on integration. However, the duration at which performance leveled off differed substantially across statistics. These differences suggest multiple statistic-specific time-averaging windows ranging in extent from hundreds of milliseconds to several seconds. When incorporated into an observer model, the statistic-specific time-averaging windows reproduced human behavior for naturalistic textures, including the apparent variation in integration that occurs for more and less stationary sounds. The results suggest a spectrum of statistical receptive fields in the auditory system and show that multiple fixed receptive fields can account for complex behavioral characteristics with real-world sounds.

## Results

The auditory texture model with which we and others have worked measures time-averaged statistics from 2 stages of a standard peripheral front-end (Figure 1b). The two stages encompass bandpass audio filtering intended to capture cochlear tuning, followed by bandpass modulation filtering to capture midbrain processing. The model contains many different classes of statistics, all of which are needed to account for texture perception (15). To assess whether different statistics might have different integration time scales, we partitioned the texture statistics into 14 different classes (shown in Figure 1c) and probed for integration limits individually for each class.

We asked listeners to discriminate between two textures that had distinct statistics, and measured discrimination thresholds as a function of stimulus duration (Figure 2a&b). Thresholds should decrease with stimulus duration, as statistic estimates become more accurate for larger samples. However, if the averaging is limited by an obligatory receptive field of finite extent, the improvement should only occur up to a point. The improvement with duration might also be limited by internal noise, as the increase in precision gained by averaging over longer extents could eventually be outweighed by noise that is added to statistical estimates.

**Figure 2.**
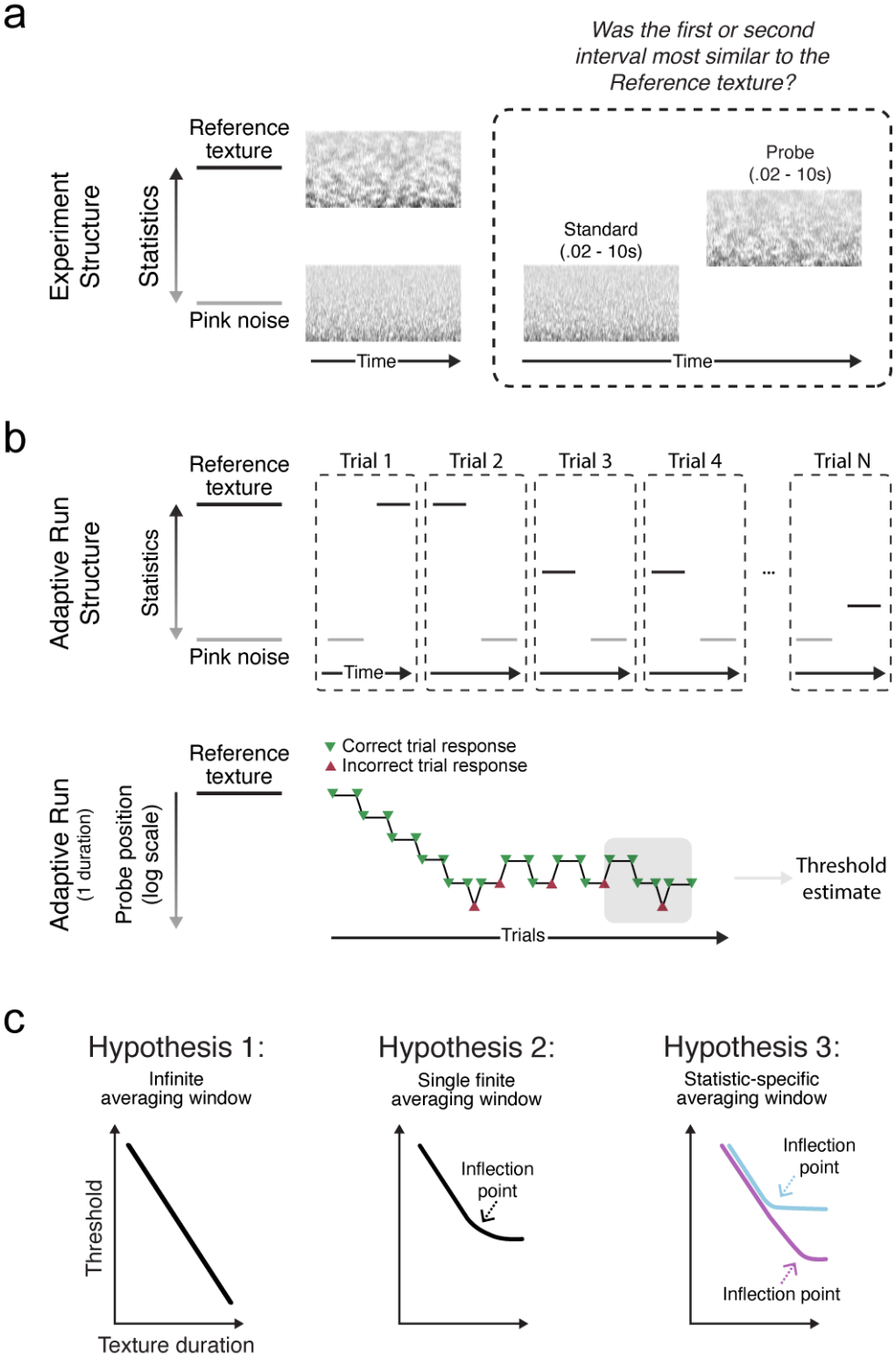
Hypotheses and design of Experiment 1. **a)** Participants discriminated texture excerpts varying in one of 14 classes of statistic (corresponding to 14 sets of conditions in the experiment). Participants judged whether the standard or the probe was most similar to a reference texture. The texture probe varied on a line in the space of statistics between a Noise and Reference texture. The Standard had the same statistics as the Noise. **b)** Top: Participants completed a block of trials related to particular reference texture, that together formed an adaptive run. Within an adaptive run the standard and probe were the same duration. Bottom: Example adaptive run depicting the 2-down, 1-up adaptive procedure, where a green symbol corresponds to a correct trial response and a red symbol corresponds to an incorrect trial response. The threshold was estimated by averaging the probe statistics from the last four reversal points of the sequence. The adaptive run was repeated for all experiment durations, which range from 20ms to 10s. **c)** Hypotheses to be tested. Hypothesis 1: Discrimination thresholds should decrease with stimulus duration, as statistic estimates become more accurate for larger samples. Hypothesis 2: the averaging of statistical estimates is limited by an obligatory receptive field of finite extent that is the same for all statistics classes. Hypothesis 3: the extent of averaging is statistic-specific, varying in extent across statistic classes.

To our knowledge, the only previous attempts to measure the duration dependence of discrimination thresholds for auditory statistical properties involved either sound intensity (28–30) or amplitude modulation power (31–33). These studies found some evidence for thresholds that level off as stimulus duration increases, and for variation in the duration dependence across statistics, though with some inconsistencies across studies, and with fairly short time scales (less than half a second in all cases).

We sought to answer four main questions. The first question was whether thresholds for each of a large set of statistical properties would improve continuously with duration (Hypothesis 1 in Fig. 2c) or level off at a particular stimulus duration, as might be expected if there were a well-defined obligatory integration window, akin to a receptive field, that limits the extent of time-averaging (Hypothesis 2 in Fig. 2c). The second question was whether the critical duration would differ across statistic classes (Hypothesis 3 in Fig. 2c). The third question was whether any variation in critical durations would systematically relate to the statistical property being measured (Fig. 2c). The fourth question was whether temporal limits on performance could be accounted for by an integration window as opposed to internal noise (which might place limits on the extent to which thresholds can improve with duration).

We partitioned the texture statistics into 14 classes. These classes varied in functional form (including correlations, variances, and means) and in the frequency channels they were computed over. In particular, we partitioned statistics according to both audio frequency channels and modulation rates, as it seemed plausible that these might influence integration times (31, 32). The 14 classes are shown in Fig. 1c. We make no claim that these classes are fundamental, but they span a range of different types of measurements and seemed a reasonable choice with which to probe for differences in integration windows across statistics.

### Experiment 1: Texture discrimination threshold measurements

Listeners discriminated between two textures with distinct statistics, a standard and a probe, that varied in duration from trial to trial (Figure 2a). Because sound textures are defined in a relatively high dimensional space, every trial was based on a “reference” texture that defined a line in the space of statistics (extending from Gaussian pink noise; see Methods) along which stimuli should be compared (see Figure 1c for examples). The statistics of the reference texture were intended to have fairly extreme values for the statistics being varied in the experiment, while having values close to those for noise for other statistics. We then sampled the probe stimuli from discrete points along a line between the reference texture and noise. Although the statistics in the texture model are not completely independent of each other, we found empirically that it was possible to vary stimulus statistics within a particular class without changing the other classes much. Specifically, the difference between the statistics of the standard and probe was much larger for the manipulated statistic class than for any other (Supplementary Figure 1).

On each trial, listeners heard a “standard” stimulus with the statistics of pink noise, and a “probe” stimulus that had statistics at some point between the reference and the noise, and judged which of the two stimuli was most similar to the reference texture (Figure 2a). Listeners performed the experiment in blocks of trials organized as an adaptive procedure to estimate the discrimination threshold for a particular statistics class and stimulus duration (Figure 2b). To familiarize listeners with the dimension of stimulus variation, the reference and noise texture stimuli were presented prior to a block of trials based on the reference.

### Human statistical judgments show signatures of finite integration

Figure 3a shows human discrimination thresholds for each of the 14 statistics classes tested in the discrimination experiment. For every statistic class, performance improved with probe duration (within-participant permutation tests, all p = 0.0014, Holm-corrected across 14 classes) and then showed signs of leveling off. Specifically, in every class, thresholds decreased less steeply over the longer half of the tested durations than over the shorter half (p = 0.0014, sign-flip permutation test comparing the slope of threshold vs. log-duration over the shorter and longer halves of the tested durations for each participant, Holm-corrected). This result is consistent with the idea that all 14 classes of statistics are estimated using windows of limited extent.

**Figure 3.**
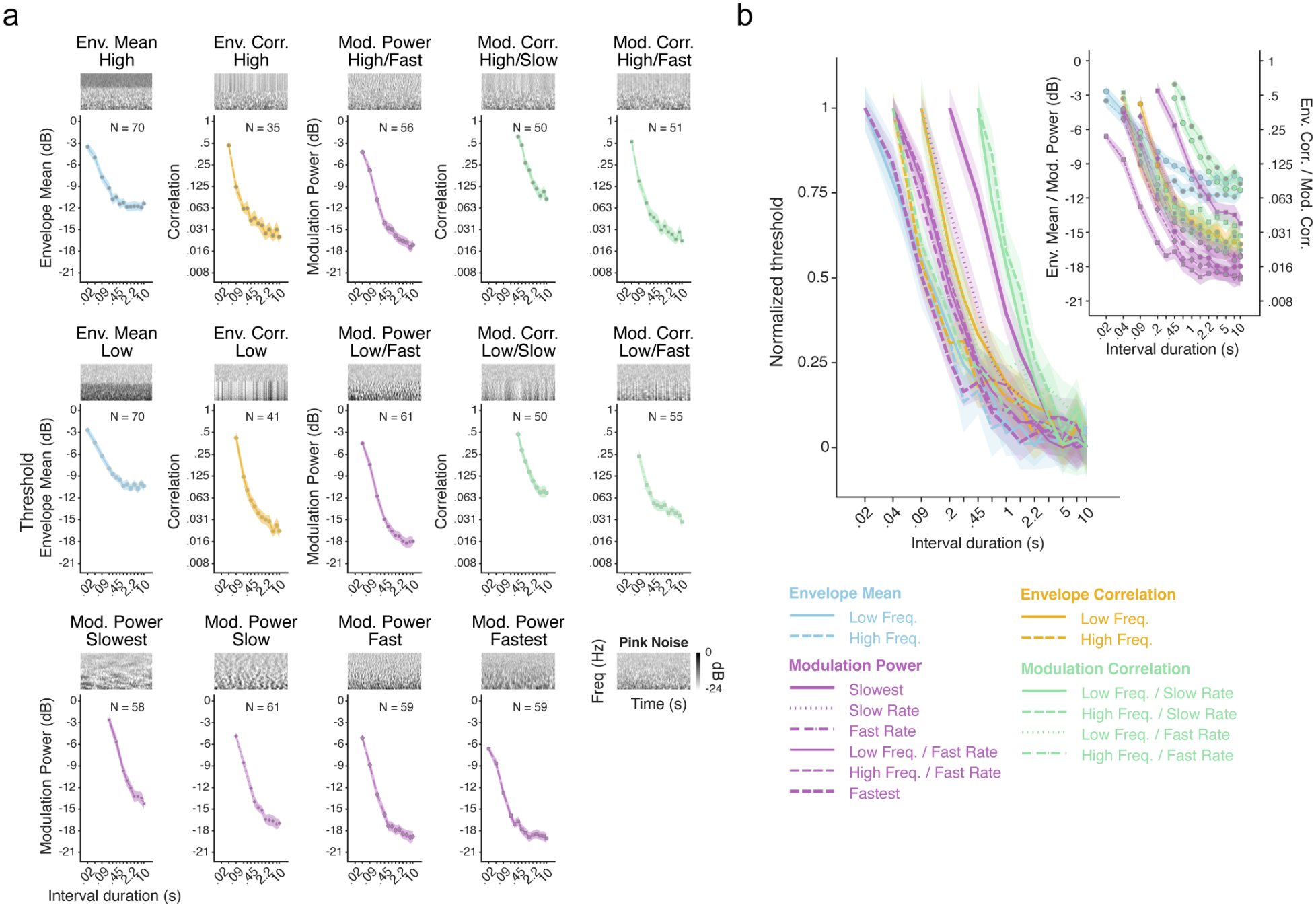
Results of Experiment 1. **a)** Discrimination threshold vs. stimulus duration for each of the 14 statistics classes we tested. Shaded region indicates 95% confidence interval of individual data points, obtained via bootstrap (10,000 samples). Sample size indicated as N for each experiment. Cochleagram for each reference texture is shown above the threshold curve. For comparison, pink noise is show in the bottom right corner. **b)** Summary plot showing the thresholds for the 14 statistics classes. The main plot shows thresholds after min-max normalization within each statistic class. The inset shows threshold on their native y-axis.

### Integration timescale appears to vary across statistics

The duration at which thresholds leveled off varied across statistics. To visualize this effect we min-max normalized each threshold curve and plotted them on the same graph (Figure 3b). To substantiate the differences between statistic classes we ran permutation tests to test for an interaction between the effect of stimulus duration and the statistic class. Over the duration range common to all fourteen experiments (0.45-10s), normalized thresholds differed across statistics classes (Welch’s F = 16.11, p<0.001). These results are intuitively consistent with the hypothesis that different statistics have different integration timescales.

### Ideal observer improves continuously with stimulus duration

To help clarify the results that should be expected from different candidate computational mechanisms, we built an observer model and ran it on the experiment. The model operated on the raw stimulus audio and performed the same task as the human participants, using a decision rule incorporating knowledge of how stimuli are generated (basing decisions on the manipulated statistic class).

Each trial involved five steps. First, each of the three stimuli defining the trial (reference, standard, and probe) was processed by the auditory texture model (Fig. 4a), with statistics in each statistics class calculated using an averaging window (that varied in extent depending on the model variant). Second, additive internal noise was applied to each measured statistic (for the model variants that include internal noise; Fig. 4b). Third, for each statistic class, the statistics of the standard and probe were projected onto the line between the noise and reference statistics, as this line defined the decision variable for the task. For each statistic class, we then measured the distance between each of the standard and probe, and the reference, along this line. Fourth, a model-dependent weighting was applied to the distances for each of the 14 statistic classes. The purpose of this weighting was to incorporate the classes other than the one that was varied on that trial, on the assumption that an observer might not perfectly isolate the stimulus properties relevant to the reference stimulus for the trial. Because other classes of statistics were not consistently different between the standard and the probe, their inclusion in the decision process would impair performance. Fifth, the stimulus (standard or probe) whose projection was closest to reference was chosen as the model’s decision.

**Figure 4.**
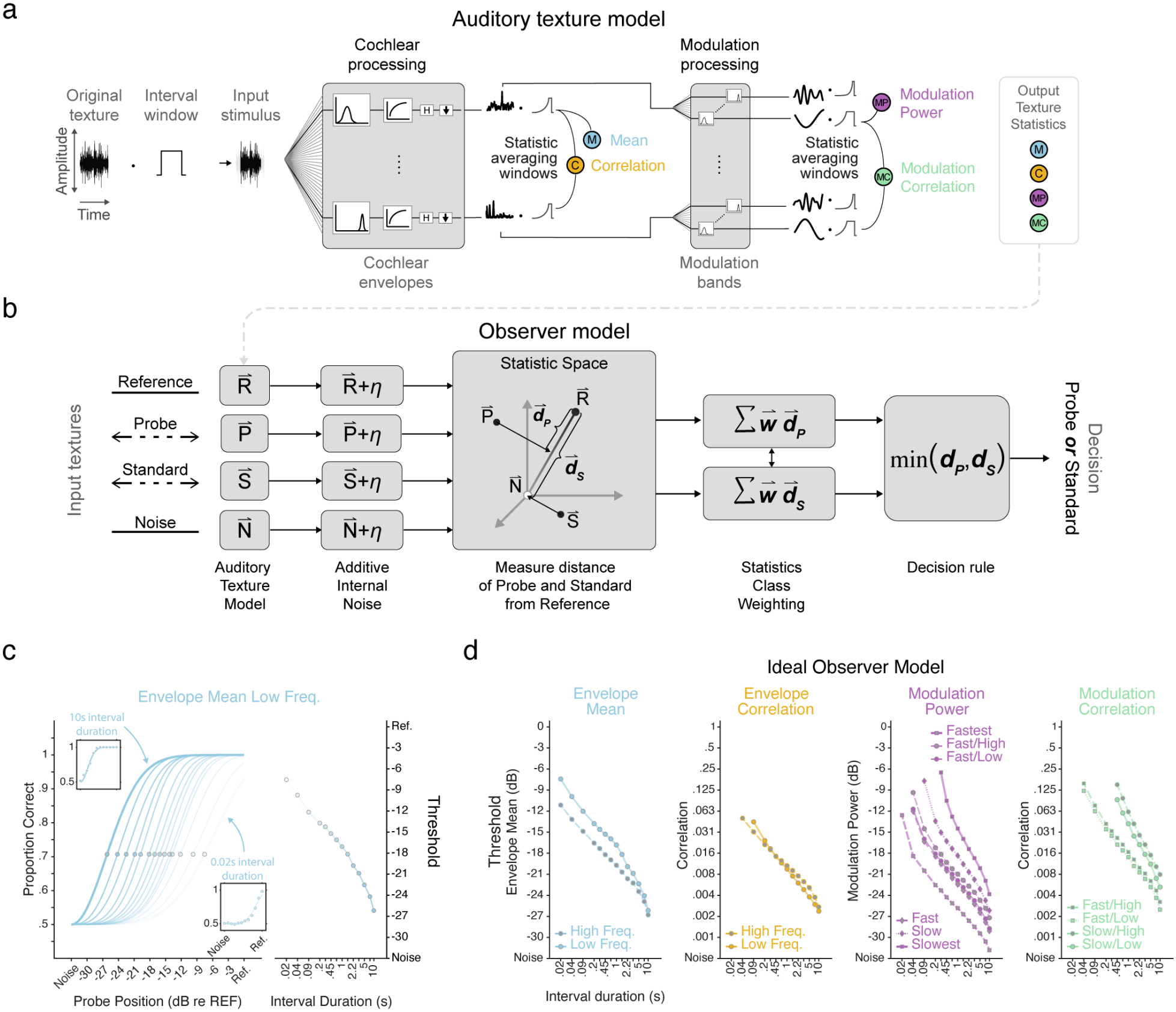
Observer model designs and comparisons. **a)** Auditory Texture Model with temporal integration windows. Statistics were measured from an auditory model capturing the tuning properties of the peripheral and subcortical auditory system, as in the standard model, but the statistics were averaged over windows with variable durations. The texture statistics included envelope mean, pairwise correlations, modulation power, and modulation correlation statistics. **b)** Observer model. The model performed the same psychophysical task as human participants (judging which of the standard and probe were closer to the reference). The model first computed the statistics for the four input textures (Reference, Probe, Standard, and Noise) from the auditory texture model with temporal integration windows (panel A). The distance between the Reference and each of the Standard and Probe were computed for each statistics class after projecting onto the Noise-Reference line. The distances for each class were weighted and summed to yield a total distance. Finally, the Probe or Standard interval that had the smallest distance from the Reference was selected as the model’s response. **c)** Observer model threshold curves were obtained by fitting psychometric functions to the observer model outputs. Left panel shows the psychometric functions for an observer model that averages over the entire stimulus input. Insets show model’s proportion correct as a function of the probe position for the 10s interval (top-left inset) and 20ms interval (lower-right inset). The threshold was obtained as the statistic difference yielding 70.7% correct on the psychometric function (shown by open symbols on the fitted psychometric functions). Right panel shows thresholds vs. duration for the same observer model (that averaged over the entire stimulus). **d)** Ideal observer model results for all statistic classes. The observer model averaged over the entire stimulus duration. Model thresholds decreased with increasing interval duration for all 14 statistics classes.

These judgments were used to measure a psychometric function, from which we estimated the model threshold as the stimulus difference producing 70.7% correct (Fig. 4c, left). We then measured model thresholds as a function of the stimulus duration (Fig. 4c, right).

Fig. 4d shows results for the ideal observer variant of the model (that integrated over the entire stimulus duration, contained no internal noise, and that perfectly weighted the stimulus statistics, basing its decision exclusively on the manipulated class). Results are grouped into four panels based on the type of statistic. The model thresholds improved continuously with stimulus duration for all classes. This result confirms the intuition that averaging over longer temporal extents should produce more precise estimates of the statistics used to generate a stimulus, enabling the model to distinguish smaller and smaller statistical differences as the stimulus duration increases. Human performance could thus also improve with duration over the range of durations tested if integration were not limited in time.

### Finite integration can explain asymptotic threshold behavior

To understand how behavior would be altered by alternative integration mechanisms, we implemented observer model variants with three types of integration, corresponding to the three hypotheses in Figure 2a (shown in more detail in Figure 5a): 1) averaging over the entire stimulus duration for all statistic classes; 2) averaging over a single finite averaging window for all statistics classes; 3) averaging over statistic-specific averaging windows. For the models whose averaging window was finite, we used windows that had a rectangular portion followed by a decaying tail, and allowed the width of both window portions to vary. We also varied whether or not the model included internal noise on the statistic estimates, and the extent to which its statistic weighting included other statistic classes in the decision (yielding four models for each hypothesis). All models apart from the noiseless ideal observer were partly defined by free parameters (specifying the window length, internal noise level and statistic weights). For model comparisons, parameters were fit to one half of the human data (train) and evaluated on the other half (test), with test results aggregated across many splits, so that models with more parameters were not favored. The models operated on the same stimuli heard by human participants.

**Figure 5.**
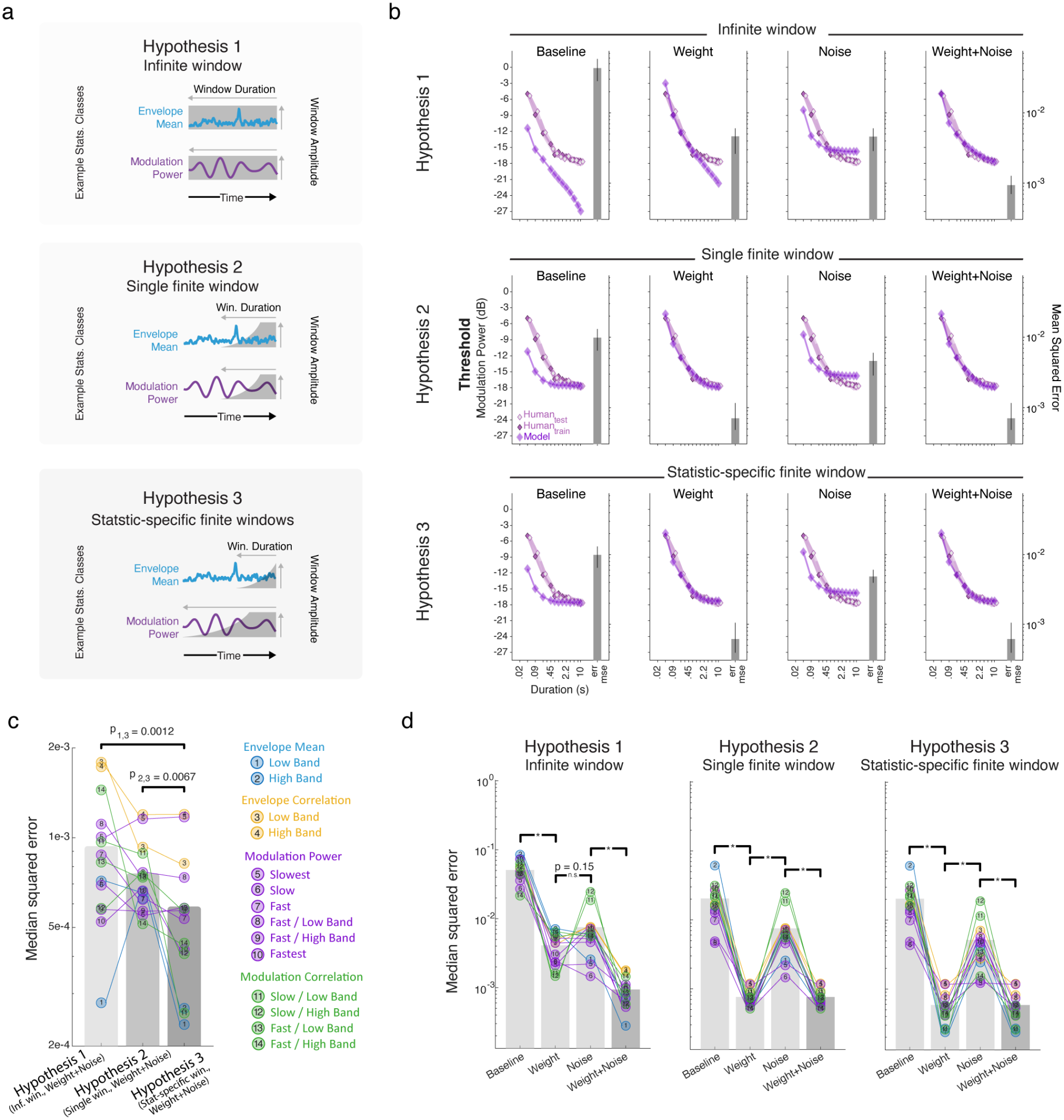
Hypothesis comparisons. **a)** Model implementation to test the three main hypotheses (Figure 2a). **b)** Model variants that cover all three hypotheses for the Modulation Power Fast statistics class (see Supplementary Figure 2–8 for all 14 statistics class results). The plots show split-halves of the data, where the model is fit to the first split (train) and the error computed between the model and human thresholds for the second split (test). The mean squared error is shown as a bar plot to the right of each model variant, averaged over 10,000 random splits. Error bars show 95% confidence intervals. **c)** Comparison of three main model variants that include noise and weighting. Results show median error across 10,000 human threshold data splits. Wilcoxon sign-rank test used to test significance between Hypothesis 1 vs. 3 and Hypothesis 2 vs. 3. **d)** Comparison of model variants for three hypotheses. Wilcoxon sign-rank test used to test significance between Baseline, + Weight, + Noise, and + Noise + Weight model variants for each of the hypotheses. The * symbol denotes p < 0.001.

To illustrate the effect of these different model choices, Figure 5b shows threshold vs. duration curves for one example statistic class, in each case comparing model and human results (analogous plots for other classes are provided as Supplementary Figures 2–8). We note a few observations. First, the ideal observer model (averaging over the entire stimulus, using only the target statistic class, and without any internal noise) yields better thresholds than humans, and also does not replicate the leveling off with duration seen in humans. Second, inclusion of a finite averaging window causes the threshold curve to level off, as expected, but on its own outperforms humans at short durations. Third, the inclusion of non-zero weights on unmanipulated statistic classes causes the threshold curve to shift up, as thresholds are worse if statistics other than those in the manipulated class are used in the decision. Fourth, internal noise can also cause the threshold curve to level off, because the improvement from integrating over more of the stimulus can be swamped by the noise. Fifth, neither the finite integration window, nor the weighting of off-target statistic classes, nor internal noise on its own is sufficient to match human results. However, for this example statistic class, the human curve can be approximated reasonably well with an infinite averaging window if both noise and statistic weighting are included, necessitating a quantitative model comparison between models embodying the different hypotheses.

Internal noise in the observer model was constrained to have the same level across statistics (achieved by setting the noise level as a fraction of the distance between the reference and noise texture). The rationale for this choice was that noise places a limit on the effect of integration (in that integration beyond a critical duration is prevented from influencing behavior). As a result, statistic-specific noise levels could provide a viable alternative implementation of statistic-specific integration windows, and do not constitute a meaningfully different computational hypothesis. To probe for the presence of statistic-specific windows, we thus chose to have the noise serve a similar function in all three main model classes. It remains possible that integration windows could be implemented in the nervous system in part by varied levels of noise, a possibility we return to in the Discussion.

To assess whether one type of integration accounted for human behavior better than others, we compared models embodying the three main hypotheses (Figure 2c), but in each case including internal noise and statistic weighting. This choice was conservative with respect to our eventual conclusion as it gives Hypothesis 1 (unconstrained integration; the null hypothesis) the best chance to fit human results (because it gives its model the most free parameters). In each case the statistic weighting and internal noise was optimized separately for each model class. We quantified the match to human results by the mean squared error on the test data. As shown in Figure 5c, across the 14 statistics classes, the model embodying Hypothesis 3 (with statistic-specific averaging windows) had significantly lower error than either that for Hypothesis 1 or Hypothesis 2 (Figure 5c; p = 0.0012 and 0.0067, respectively, Wilcoxon sign-rank test).

We also compared the effect of the inclusion of statistic weighting and internal noise on how well each model class could overall account for human results (Figure 5d). The results are largely consistent with what was suggested by Figure 5b. In particular, for models with finite integration windows, there is no evident benefit to the inclusion of internal noise. By contrast, inclusion of off-target statistic classes was necessary to account for human results.

### Integration characteristics are similar across audio frequencies

To better understand the factors underlying the variation in integration time across statistics, we compared statistic classes differing either in the audio frequency range they were based on (Figure 6a) or the range of modulation rates (Figure 6b), as these are the two dimensions spanned by the filter bank underlying the texture model. Figure 6c compares threshold curves for statistic classes calculated over either high or low audio frequency. The duration dependence of the thresholds appears similar for statistics at high and low audio frequencies; the interaction between the effect of duration and audio frequency on threshold was not significant in any of the four contrasts (Envelope Mean, Modulation Power, Modulation Correlation Slow Rates, Modulation Correlation Fast Rates; F statistics ranged from 0.81–1.34, p ≥ 0.19 uncorrected).

**Figure 6.**
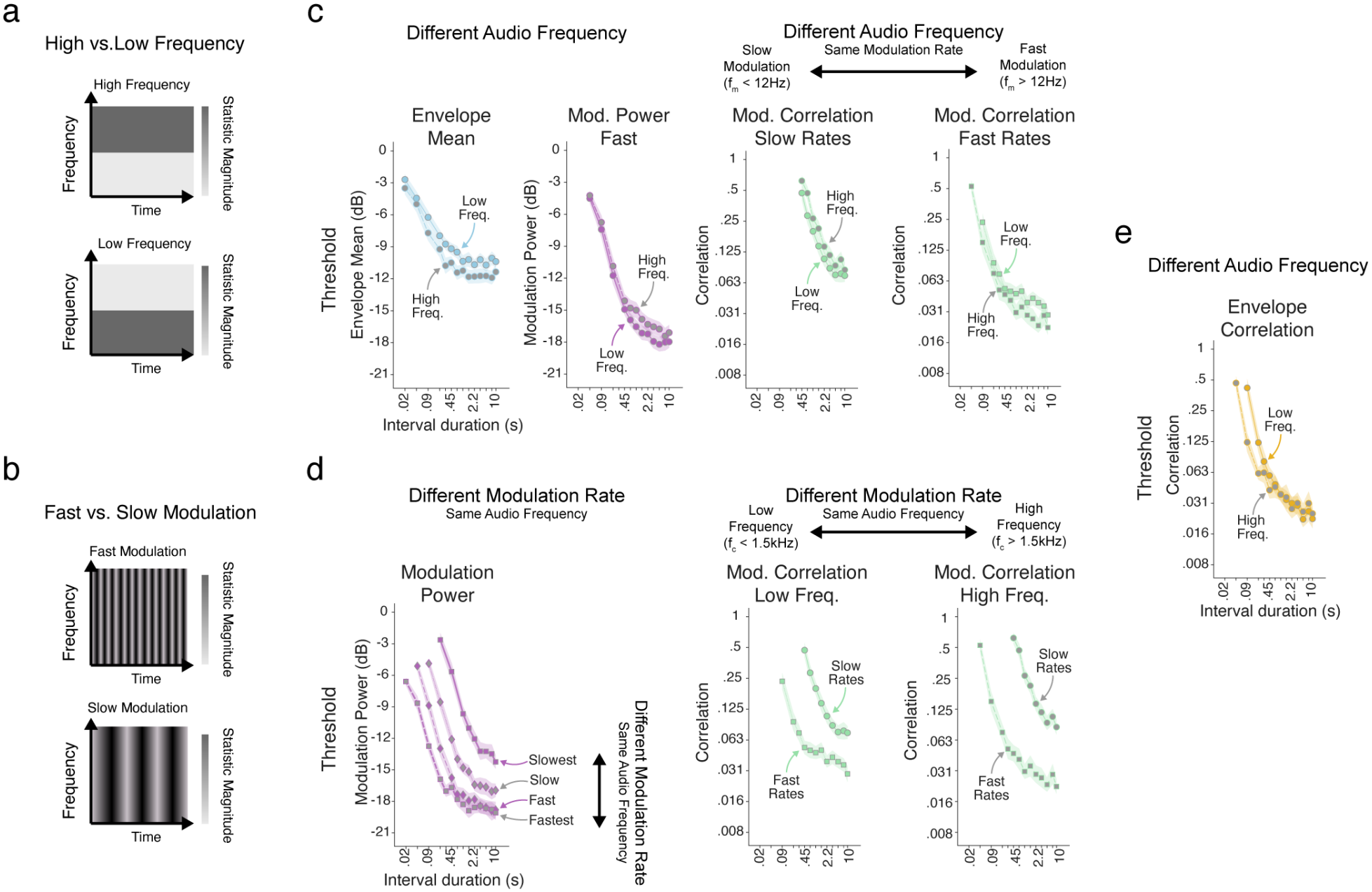
Threshold asymptote varies systematically with modulation rate but not audio frequency. **a)** Statistics classes were separated into those based on high (*f*_*c*_ < 1.5 *kHz*) and low (*f*_*c*_> 1.5*kHz*) audio frequencies. **b)** Statistics classes were also separated into faster and slower modulation rates. **c)** Overlaid plots of human threshold data for high and low audio frequency ranges. Symbols show mean threshold across participants, and error bars show SEM obtain via bootstrap. **d)** Overlaid plots of human threshold data for fast and slow modulation rates. **e)** Overlaid human threshold data for Envelope Correlation for high and low audio frequency ranges (which also differ in modulation rates; see text and Supplementary Figure 14).

### Integration characteristics systematically vary with modulation rate

By contrast, modulation power thresholds (Figure 6d) differed for fast vs. slow modulations in all three comparisons (modulation power across four rates: F = 18.5, p <0.001; Modulation Correlation Low Frequency: F = 26.3, p < 0.001; Modulation Correlation High Frequency: F = 19.8; p < 0.001, all Holm-corrected). Thresholds leveled off at longer durations for statistics based on slower modulations. One explanation is that longer integration times are needed to get enough cycles of the underlying modulation for the statistic to be estimated reliably.

The envelope correlation statistic was separated into high and low audio frequency bands, but due to the narrower filters at lower audio frequencies, the envelopes contributing to the correlation tended to have slower modulations in the lower audio frequency range (Figure 6e and Supplementary Figure 14). Accordingly, thresholds leveled off at a later duration for the low-frequency envelope correlation than the high-frequency envelope correlation (F = 9.81, p < 0.001, Holm-corrected).

Overall, these results indicate that integration time depends substantially on modulation rate but is largely independent of audio frequency.

### Averaging window shapes threshold curve

It is apparent from Figure 3a that the human threshold curves have somewhat different shapes across the statistic classes we examined, and not all of this variation seems to be explained by the position of the asymptote. For instance, the Envelope Mean Low band class shows a relatively flat threshold curve after an “elbow point”, whereas the Modulation Correlation Fast/High band shows a softer asymptote (Figure 3a). To better understand whether this variation could be explained by differences in the shape of the averaging window, we compared thresholds vs. duration for observer models with different window shapes. The windows could either be purely rectangular, or purely exponential, or be a combination of both (Supplementary Figure 17).

Supplementary Figure 17b-e shows the human threshold curves for 4 example statistic classes, along with the threshold curves for each type of window (using the best-fitting window length, noise, and statistic weighting parameters). Different classes are best accounted for by different window shapes. In particular, a decaying tail is critical to capturing the softer asymptote that is evident for some statistic classes. Intuitively, a rectangular window gives identical statistic estimates for all durations longer than the window, such that the threshold curve flattens out. By contrast, the decaying tail down-weights more distant portions of the signal even when they fall within the window, such that the thresholds decrease with increasing signal duration, but not by as much as if integration were uniform.

### Experiment 2: Measured integration windows account for real-world texture discrimination

The apparent presence of different integration windows for different texture statistics raises the question of how the different windows might interact to support discrimination of real-world textures that vary in all statistics simultaneously. To address this question, we implemented an observer model with statistic-specific integration windows for each class of texture statistic. We set statistic-specific integration windows fit to match the human threshold-vs-duration curves. The model statistics weightings were equal for each statistic class.

To test whether multiple fixed integration windows could account for human discrimination of textures that vary in all statistics classes simultaneously, we ran the model on a previously published texture discrimination experiment (22), referred to here as Experiment 2 (Figure 7a). In the original experiment, listeners judged which of two texture excerpts was most similar to a reference texture, but unlike in Experiment 1, the reference textures were real-world textures, and the texture excerpts varied in all statistics between the reference and mean texture. The experiment also measured performance for a fixed statistic difference between excerpts, rather than measuring thresholds. In the original experiment, human performance improved with duration, but levelled off after ~2s (Figure 7b, left).

**Figure 7.**
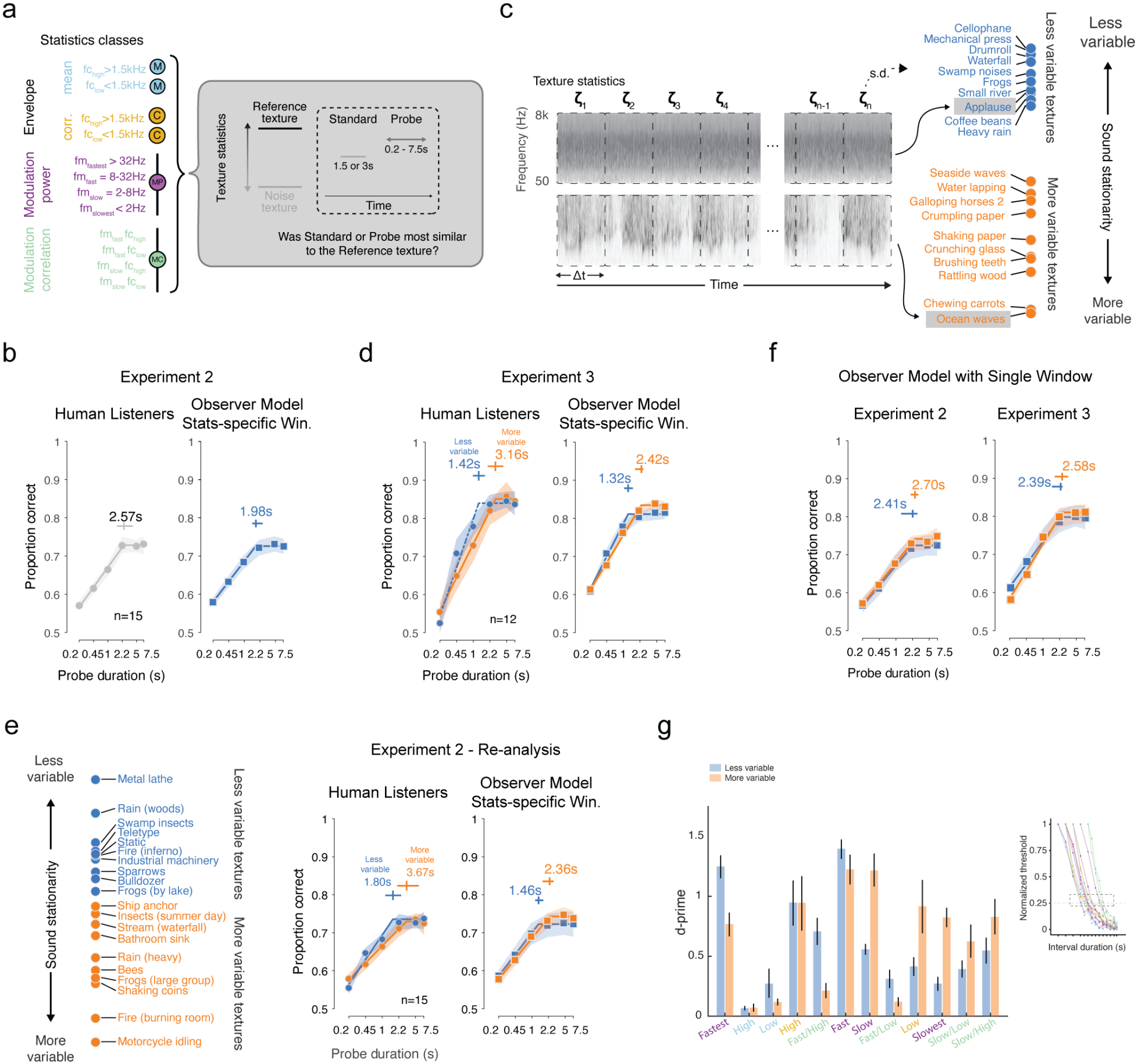
Multiple fixed integration windows replicate discrimination results with realistic textures. **a)** Structure of texture discrimination experiments (here described as Experiments 2 and 3; human results were published previously (22)). In the experiment, listeners judged whether the standard or probe stimulus was most similar to a reference texture. The stimuli again varied on the line between the noise and the reference texture statistics, but unlike Experiment 1, the reference textures were real-world textures, and all statistic classes varied at once. **b)** Human and model results for Experiment 2. Shaded region indicates SEM of individual data points, obtained via bootstrap. Solid line shows piecewise linear ‘‘elbow’’ function fit intended to quantify the inflection point in the results. Vertical line segment indicates fitted inflection point position in seconds. Error bars on vertical line segments show 95% confidence intervals on the inflection point (via bootstrap). **c)** Variability in texture statistics for the 20 reference textures used in Experiment 3. The reference textures were selected to create two distinct groups based on the temporal variability of their statistics. **d)** Human and model results for Experiment 3. Same conventions as panel b. **e)** Human and model results for Experiment 2, with results separately analyzed for textures divided post-hoc into more and less variable groups. **f)** Results for model with single averaging window (Hypothesis 2) for Experiments 2 and 3. In each case the model does not show a significant difference in inflection point for the two sets of textures, indicating that statistic-specific integration is necessary to reproduce the difference in results for more and less variable textures. **g)** Left plot shows the discriminability (quantified as d-prime) of the statistics of the two stimuli in Experiment 3 for individual classes of statistics, calculated and plotted separately for the more and less variable textures of Experiment 3. Statistic classes are ordered on the x-axis according to presumptive integration time inferred from Experiment 1. Specifically, the ordering of the statistics classes was obtained by identifying the duration at which the threshold from Experiment 1 (Figure 2g; shown as inset on right) reached 25% of its minimum. Error bars show 95% CI obtained via 1,000 bootstraps. Texture statistics for each class were measured using the statistic-specific averaging windows for to the Experiment 1 data. See Supplementary Figure 11, for window shapes. Statistics with shorter integration times tend to be more discriminable in less variable textures, whereas statistics with longer integration times tend to be more discriminable for more variable textures.

Despite having multiple integration windows ranging from hundreds of milliseconds to several seconds, the model performance also improved with duration and then leveled off after a few seconds, qualitatively replicating human performance on this task, and exhibiting an inflection point close to that seen for human discrimination (Figure 7b, right). This result indicates that human behavior in more natural settings (where textures vary simultaneously in all statistics) can be accounted for as the joint consequence of a spectrum of receptive fields varying in their temporal extent.

### Experiment 3: Multiple fixed integration windows replicate effects of texture variability

Another previously described feature of human texture perception is a dependence on stationarity. Specifically, textures that are more variable over time (less stationary) exhibit signatures of being integrated over longer temporal extents than textures that are less variable (more stationary) (22, 23). One possibility is that statistical estimation dynamically scales its integration with the variability of the input, as might be needed to obtain stable estimates of statistics. However, the apparent presence of different integration windows for different statistics suggests an alternative possibility – that the averaging does not in fact change with the stimulus, and that discrimination might instead be limited by different statistics in the two cases, with statistics with longer integration windows dominating discrimination of more variable textures. We used the observer model to test whether a set of fixed integration windows could account for the observed effects of stimulus variability.

We ran the model in an experiment previously run with human listeners (22), referred to here as Experiment 3). In the experiment, textures were divided into two groups based on their temporal variability (Figure 7c). Participants performed the same task as in Experiment 2 (Figure 7a). Human discrimination performance showed a different inflection point for the two texture groups (Figure 7d, left), with performance leveling off earlier for the less variable textures and later for the more variable textures (p=0.004, comparing the inflection points via bootstrap across participants).

As shown in Figure 7d (right), the model qualitatively replicated this effect despite having fixed statistical receptive fields: the model’s performance asymptote occurred at a shorter duration for the less variable textures and a longer duration for the more variable textures (p<0.001, via bootstrap across trials).

As a further test of this effect in the model, we reanalyzed Experiment 2, dividing the textures by variability (Figure 7e) and separately analyzing their results. Humans again showed a significantly later inflection point for the more variable textures (p=0.041, via bootstrap across participants), and the model reproduced this effect (p=0.0037). We note that the textures in Experiment 2 were distinct from those in Experiment 3, and which were not selected to maximize differences in variability.

Can a model with a single averaging window account for the differences in results between more and less variable textures? When we instead used the model with a single fixed averaging window for all statistics classes, fit jointly across classes (Hypothesis 2), we obtained a different result that was distinct from the effect seen in humans (Figure 7f). For this single-window model, the inflection points were similar for the two groups of textures in both experiments, and not significantly different (Exp 2. p=0.39, Exp 3. p=0.77). This result suggests that statistic-specific integration is essential to accounting for the human results.

To better understand the origin of this effect, we examined the statistical differences between the stimuli being discriminated in Experiment 3, plotting them separately for the two groups of textures (Figure 7g). We expressed the statistical difference between stimuli as d’ and plot the results in order of integration times estimated from Experiment 1. This analysis shows that statistic classes with shorter integration windows (left) tend to better differentiate the less variable textures (higher d’), whereas statistic classes with longer integration windows (right) better differentiate the more variable textures. The different behavior for more and less variable textures can thus be explained by discrimination being supported by different statistics in the two cases. These results show that seemingly adaptive integration behavior can be mediated by a system that does not actually change its characteristics.

Overall, the observer model results suggest that a system with multiple fixed integration windows can mediate the time-averaging behavior evident in human texture perception.

## Discussion

We probed for statistical receptive fields by measuring discrimination of different types of sound statistics as a function of stimulus duration. In all cases thresholds improved with duration but then leveled off (Fig. 3a). The inflection points differed substantially across statistics, being determined largely by the modulation rates underlying the statistic (Fig. 6). An observer model that performed the same task on the same stimuli indicated that the pattern of human performance was best accounted for by statistic measurements made with integration windows that were different for different statistics (Fig. 5c). The same model, when given different fixed integration windows for different statistics (fit to the human threshold data) reproduced human texture discrimination with realistic textures varying in multiple statistics at once, including the apparent adaptation to variability evident in human judgments (Fig. 7d&e). By contrast, the difference in human results for textures with more and less variable statistics was not reproduced by a model with a single integration window for all statistics (Fig. 7f). The results suggest a set of statistical receptive fields that span a large range of timescales, and that are an order of magnitude longer than receptive fields previously measured in the auditory cortex.

### Relation to prior work

Temporal receptive fields have been well documented in both the visual and auditory systems. In early stages of sensory systems (e.g. up to primary sensory cortices) receptive fields generally correspond to linear kernels that respond most strongly to particular features in the input (9–11). At later stages of sensory systems, and beyond (in systems responsible for language and other cognitive functions), receptive fields have been characterized by scrambling paradigms, measuring the timescale at which re-ordering segments of natural stimuli ceases to influence brain responses (7, 8, 12, 13, 34). In both cases the receptive fields are characterized by sensitivity to ordered temporal patterns of stimulation.

Our results extend the idea of temporal receptive fields to statistical estimation, in which the measurements made by receptive fields are averages over time of other sensory measurements. The resulting measurements are thus insensitive to many aspects of the particular temporal patterns of stimulation, instead measuring their average properties. Statistical receptive fields could naturally be constructed by averaging the responses of traditional receptive fields over time, and thus inevitably span longer time scales than previously characterized sensory mechanisms.

Previous texture models have generally computed statistics by averaging over the entire extent of the stimulus (14–16, 35, 36). The present results suggest that averaging in the auditory system instead occurs over relatively fixed windows, the length of which varies across statistics. Texture models must incorporate these fixed averaging windows to fully account for perception. Texture representations thus seem best conceived as a set of time series of statistical estimates, with each time series computed using a statistic-specific integration window. The results here do not provide evidence that listeners have access to any but the most recent estimate of statistics from such time series. However, it is possible that other tasks could reveal access to a temporal trajectory of measured statistics. Humans appear to have some ability to discern changes in textures over time (37), as when we hear rain, or applause, changing in intensity, and this ability may be mediated by a series of statistical estimates.

The term ‘temporal integration’ is used in many ways in perceptual and cognitive science (38, 39), but the most similar conception to the statistical averaging demonstrated here comes from sound energy measurements studied in the context of loudness perception (29, 40). Loudness is typically modeled as a function of the energy averaged over a short temporal window, on the order of a few hundred milliseconds. This time constant is roughly consistent with the threshold-vs-duration curve measured here for discrimination of the envelope mean statistic, which is closely related to the energy quantities used in models of loudness (41).

The most relevant other prior reference point is modulation perception, which is often modeled with power measurements (42) that must be integrated over some time interval. Rate-specific integration windows for modulation power were proposed in the context of speech intelligibility modeling (43), with the windows scaling with modulation rate (consistent with the results here). Earlier psychoacoustic studies found that thresholds for the discrimination of sinusoidally-modulated pure tones did not decrease past a critical duration that scaled with the modulation rate (31, 32), also consistent with the effects we report here. However, these studies only examined relatively fast modulations and thus found relatively short integration times. Relative to this and psychoacoustic work on loudness, our contribution is to show that integration limits are a general property of statistical discrimination, to show that they span from relatively short to relatively long durations, to show that they cannot be explained with internal noise, and to show that they are relevant to the perception of naturalistic sounds.

### Limitations and caveats

The experiments reported here used fourteen classes of statistic from a standard texture model, but these classes are clearly not exhaustive. To completely update models of texture perception it will be important to examine higher-order modulations (16), which influence texture perception to some extent. It could also be interesting to explore integration windows for spectrotemporal modulation filters (44) believed to describe responses in primary auditory cortex (45), which may provide an alternative basis for texture perception (35, 36), or statistics of more complicated auditory models that better describe non-primary auditory cortex (46, 47).

Although we found we could explain differences in apparent integration times for more and less variable textures using a set of fixed integration windows, the results do not preclude the possibility that there could be active changes in integration time scales in other contexts. Such changes are common in early stages of the visual system (24–27), but it remains unclear whether analogous effects occur in audition.

We found little evidence that humans are limited by internal noise, in that the addition of noise to the observer model did not improve fits to human data. This result is consistent with the idea that perceptual sensitivity is limited by representations rather than by noise (48). However, the noise in our model was constrained to have the same level across statistics. It is clear from the model results that internal noise can produce the qualitative leveling off of thresholds with duration seen in humans, and could account for statistic-specific differences in the position of the asymptote if the noise level is varied across statistics. In this sense, noise that varies across statistics is not obviously a distinct hypothesis from statistic-specific temporal receptive fields; it could instead be viewed as an alternative implementation of such receptive fields. Internal noise on its owns cannot obviously account for differences in the softness of the threshold-vs-duration asymptote shape that we observed in humans but perhaps could be combined with a slowly decaying integration window to yield the curves observed with humans.

### Future directions

One important open direction is to understand statistical integration windows in normative terms. The length of the integration windows suggested by our results varied across statistics by more than an order of magnitude. What is the origin of this variation? One appealing hypothesis is that integration time scales are determined by the tradeoff between measurement reliability (which increases with the extent of integration, for a stationary process) and the resolution with which changes in statistics can be detected (which decreases with the extent of integration). If some statistics are intrinsically less reliable than others, then one would expect this tradeoff to be optimized by different window lengths for different statistics. The scaling of integration time with modulation rate is qualitatively consistent with this idea, as the window length is longer for slower modulations, as would be needed to capture about the same number of cycles in the measurement. In preliminary work we found that simple empirical measures of reliability computed from natural sound textures did not quantitatively predict the measured inflection points, but this idea merits a closer look. The integration windows could also be determined in part by task constraints, which could be revealed by models optimized for tasks (e.g. environmental sound recognition (47, 49–51)).

The role of texture in auditory scene analysis (20, 23, 52, 53) raises the question of how statistical receptive fields function in scenes with multiple sources that start and stop. Previous evidence suggests two notable effects along these lines (22). First, the integration of texture is largely restricted to representations of individual sources (often termed “streams” in the auditory scene analysis literature). Second, integration is reset by salient discontinuities of the sort that might signal the beginning or end of a sound. Interactions between statistical integration and sound segregation could help reconcile the evidence for obligatory integration windows with that for fine-grained temporal resolution. For instance, intensity discrimination benefits from multiple “looks” at a signal (better for longer signals), but is not impaired by a brief level increment between the looks (54). This result could be explained by the increment being interpreted as a distinct source from the one being discriminated, with averaging being selective to the source representation.

The evidence presented here for statistical receptive fields raises the question of their neural locus. Changes in texture statistics modulate the auditory cortex (55), and statistics (e.g. correlations) computed between measured neural responses can explain aspects of texture recognition (19), indicating that the substrate of texture statistics is present in the auditory system. But thus far the neural correlate of the statistical measurement itself (i.e., the result of integrating over time) remains unclear. The few relevant pieces of evidence come from studies of sensitivity to amplitude modulation. Some auditory cortical neurons are tuned to modulation without phase locking to modulation (thus measuring something akin to the modulation power statistic common to texture models) (56, 57). However, such neurons respond primarily to relatively fast modulations, and the time scale of their integration remains uncharacterized to our knowledge. Parietal cortex has been implicated in accumulation of evidence related to amplitude modulation (58), but the limits of such integration have yet to be probed.

The fact that many of the time scales we measured are much longer than typical receptive fields in the auditory system seems noteworthy. Much longer temporal receptive fields are evident elsewhere in the brain (7, 8), so it is possible that the integration implicated by our results is not happening in what is traditionally considered the auditory system. Alternatively, the integration could be mediated by some form of feedback (59) or adaptation (60–63) that could make it possible to read out statistics within the auditory system.

It is intriguing to speculate that temporal statistical receptive fields might be present in other sensory systems. Visual texture representation has been primarily characterized for spatial statistics (64), but temporal integration of a statistical nature has been documented for motion (5), and presumably occurs for other time-varying visual signals (65). Moreover, biological motion exhibits signatures of being integrated over longer time scales than translational motion (4), providing some indication that a comparable spectrum of temporal receptive fields could exist in vision.

## Methods

### Auditory texture model

The auditory texture model processed an input sound texture waveform using a cascade of filter banks and measured statistics of their outputs. The filter bank cascade was identical to that described in an earlier paper, which was a modification of the original McDermott and Simoncelli model (22). The first filter bank approximated the bandpass filtering of the cochlea. The envelopes of the output of these filters were then filtered with a temporal modulation filter bank (15). The “texture” statistics measured from these representations consisted of the mean of the cochlear envelopes, pair-wise correlations across cochlear envelopes, power from the modulation filters, and pair-wise correlations of modulation filter outputs (Figure 1b). These statistics were a subset of those used previously, chosen as those that contribute the most to texture perception (15). This section is adapted from the methods section of the original paper (22).

To simulate cochlear frequency analysis, sounds were filtered into subbands by convolving the input with a bank of bandpass filters with different center frequencies and bandwidths. We used 4^*th*^-order gammatone filters as they closely approximate the tuning properties of human auditory filters and, as a filterbank, can be designed to be paraunitary (allowing perfect signal reconstruction via a paraconjugate filterbank). The filterbank consisted of 34 bandpass filters with center frequencies defined by the equivalent rectangular bandwidth (ERB)_N_ scale (66) (spanning 50Hz to 10,000Hz). The resulting “cochlear” subbands were subsequently processed with a power-law compression (0.3) which models the non-linear behavior of the cochlea (67). Subband envelopes were then computed from the analytic signal (Hilbert transform), intended to approximate the transduction from the mechanical vibrations of the basilar membrane to the auditory nerve response. Lastly, the subband envelopes were downsampled to 400 Hz, resulting in the ‘cochlear’ envelopes shown in Figure 1b.

The second processing stage filtered each cochlear envelope into amplitude modulation rate subbands by convolving each envelope with a second bank of bandpass filters. The *modulation filterbank* consisted of 19 half-octave spaced bandpass filters (0.5 to 200 Hz) with constant Q = 2. The modulation filterbank models the selectivity of the human auditory system and is hypothesized to be a result of thalamic processing (10, 68, 69). We refer to the output of the modulation filters as ‘modulation bands’.

The model input was a discrete time-domain waveform, *x*(*t*), usually several seconds in duration. The texture statistics were computed on the cochlear envelopes, *x*_*k*_(*t*), and the modulation bands, *b*_*k,n*_(*t*), where *k* indexes the cochlear channel and *n* indexes the modulation channel. The windowing function, *w*(*t*), obeyed the constraint that ∑_*t*_ *w*(*t*) = 1.

The first statistics class measured was the envelope mean. The statistic characterizes the mean of the marginal distributions of the cochlear envelopes. The envelope mean was defined as

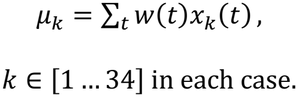

Pair-wise correlations were computed between all 34 cochlear bands. The correlation captures broadband events that would activate cochlear bands simultaneously (14, 15). The measure can be computed as a square of sums or in the more condensed form can be written as

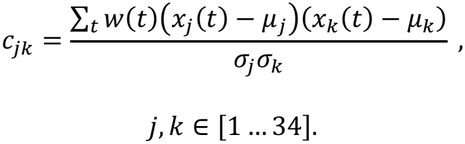

To capture the envelope power at different modulation rates, the modulation band variance was measured. The modulation power statistic takes the following form

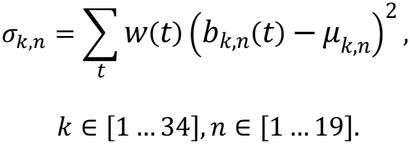

Lastly, the texture representation included correlations between modulation subbands of distinct cochlear channels. These correlations are given by

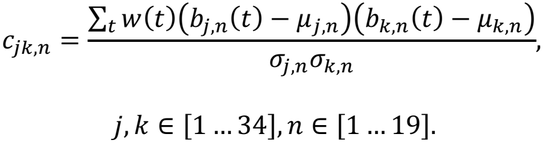

The texture statistics identified here resulted in a parameter vector, 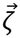, was used to generate the synthetic texture stimuli. Note that 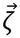 is defined to include all the classes of statistics described above. Across all statistic classes, there were 13,788 statistics in total.

### Texture stimuli synthesis

The sound texture synthesis system was extended from previously published versions (15, 22) to facilitate the generation of “texture morphs” – sound textures generated from statistics sampled from points on a line between a “reference” texture and a “noise” texture – that in this case varied in a single class of statistic. In Experiment 1, the probe stimulus on each trial was a texture morph, while the standard stimulus was an excerpt of a noise texture. In Experiments 2 and 3 both standard and probe stimuli were morphs. This section describes the synthesis procedures for Experiment 1.

The system first measured the sound texture statistics from an input sound waveform. The measured statistics included the statistics described above (mean of the cochlear envelopes, pair-wise correlations of the cochlear envelopes, the power from a set of modulation filters, and correlations measured between cochlear bands for a given modulation rate).

The noise texture statistic vector, 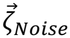, was created from a set of pink noise samples. Because the samples were finite, we needed to average across a large number of samples in order to obtain a close approximation of the pink noise texture statistics, were the sample infinitely long. We began by measuring the statistics of 1,000 pink noise samples that were 10s in duration and had a sample rate of 20 kHz. We then averaged in the space of statistics across the 1,000 samples. This resulted in one texture statistics vector that approximated the statistics of an infinitely long pink noise sample.

For Experiment 1, the reference texture statistic vector, 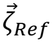, was created by manipulating the value for 1 of the 14 statistics classes, while holding the 13 classes fixed to the pink noise statistics. We found we were able to successfully synthesize textures with statistics close to 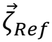, in the sense that the target statistic class was varied while keeping the other statistic classes anchored to pink noise. However, there was some deviation of the unmanipulated statistics, as will be described below. For Experiments 2 and 3, the reference texture statistic vector was the statistics measured from one of a set of real-world texture recordings.

For each texture stimulus (reference, noise, or morph), the target statistics were imposed on the cochlear envelopes and modulation bands of a 12-s Gaussian noise seed using an iterative procedure that adjusted the statistics of the synthetic sound to match the statistics of the target. Each iteration involved four steps (16, 22). First, gradient descent was performed on the modulation bands to cause their statistics (here, the modulation power statistics) to approach those of the target. Second, the adjusted modulation bands were inverted to generate new cochlear envelopes. Third, gradient descent was performed on the cochlear envelopes to cause their statistics (here, the envelope mean, coefficient of variation, and pairwise correlations) to approach those of the target. Fourth, the cochlear envelopes were inverted to generate a new sound waveform. Gradient descent used the limited-memory Broyden–Fletcher–Goldfarb–Shanno (L-BFGS) optimization algorithm. The iterative alternation of gradient descent on the modulation bands and cochlear envelopes and their inversion to the sound waveform was typically sufficient to generate a waveform with statistics very close to those of the target. The success of the synthesis was assessed by the ratio of the summed squared target statistics in a statistic class to the summed squared residual for that class. We required that each class be imposed to at least 30 dB by this measure. By seeding the synthesis system with different samples of random noise, the procedure could generate distinct exemplars of a synthetic texture that possessed similar texture statistics.

There were 14 classes of statistics. The statistic classes comprised the cochlear envelope mean low (*f*_*c*_ < 1.5kHz) and high (*f*_*c*_ > 1.5kHz) bands, cochlear envelope pairwise correlations low (*f*_*c*_ < 1.5kHz) and high (*f*_*c*_ > 1.5kHz) bands, and subsets of the modulation band power and correlation statistics. The modulation bands were divided into classes from slowest modulation rates to fastest modulations rates (*f*_*m*_ ≤ 2Hz, 2 < *f*_*m*_ ≤ 8Hz, 8 < *f*_*m*_ ≤ 32Hz, *f*_*m*_ > 32Hz). The modulation correlation bands were divided into classes that spanned both modulation rate and audio frequency, including slow/low (*f*_*m*_ < 12Hz, *f*_*c*_ < 1.5kHz), slow/high (*f*_*m*_ < 12Hz, *f*_*c*_ > 12kHz), fast/low (*f*_*m*_ > 12Hz, *f*_*c*_ < 1.5kHz), and fast/high (*f*_*m*_ > 12Hz, *f*_*c*_ > 1.5kHz) bands. The resulting sound texture parameter vector, 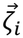, included 14 texture statistics classes, where *i* denotes the statistics class.

The reference texture statistics for the 14 classes were selected to provide an audible difference from pink noise. The reference statistics were selected to either be a scaled value of the pink noise statistics, for the envelope mean and modulation power, or a correlation value of 1, for the envelope correlation and modulation correlation. The reference textures statistics values are presented in Table 1.

**Table 1.** 14 Statistics classes with name, cochlear frequency and modulation band range, number of parameters per band and number of parameters included in the target statistics class. The reference values are scaled relative to pink noise (p.n.) or reported in absolute value.

|  | Statistics Class Name | Range | Reference value | Band |  | Num. Params. |
|  |  |  |  | Coch. | Mod. |  |
|---|---|---|---|---|---|---|
| 1 | Envelope Mean – Low Band | f<sub>c</sub> < 1.5kHz | 1.5x re p.n. | 18 | 0 | 18 |
| 2 | Envelope Mean – High Band | f<sub>c</sub> > 1.5kHz | 1.5x re p.n. | 18 | 0 | 18 |
| 3 | Envelope Correlation – Low Band | f<sub>c</sub> < 1.5kHz | 1 | 18 | 18 | 324 |
| 4 | Envelope Correlation – High Band | f<sub>c</sub> > 1.5kHz | 1 | 18 | 18 | 324 |
| 5 | Modulation Power – Slowest | f<sub>m</sub> ≤ 2Hz | 8x re p.n. | 36 | 5 | 180 |
| 6 | Modulation Power – Slow | 2 < *f<sub>m</sub>* ≤ 8Hz | 4x re p.n. | 36 | 4 | 144 |
| 7 | Modulation Power – Fast | 8 < *f<sub>m</sub>* ≤ 32Hz | 4x re p.n. | 36 | 4 | 144 |
| 8 | Modulation Power – Fast/Low Band | 8 < *f<sub>m</sub>* ≤ 32Hz, *f<sub>c</sub>* < 1.5kHz | 4x re p.n. | 18 | 4 | 72 |
| 9 | Modulation Power – Fast/High Band | 8 < *f<sub>m</sub>* ≤ 32Hz, *f<sub>c</sub>* > 1.5kHz | 4x re p.n. | 18 | 4 | 72 |
| 10 | Modulation Power – Fastest | 32 < *f<sub>m</sub>* | 2x re p.n. | 36 | 5 | 180 |
| 11 | Modulation Correlation – Slow/Low Band | *f<sub>m</sub>* < 12Hz, *f<sub>c</sub>* < 1.5kHz | 1 | 36 | 9 | 2916 |
| 12 | Modulation Correlation – Slow/High Band | *f<sub>m</sub>* < 12Hz, *f<sub>c</sub>* > 1.5kHz | 1 | 36 | 9 | 2916 |
| 13 | Modulation Correlation – Fast/Low Band | *f<sub>m</sub>* > 12Hz, *f<sub>c</sub>* < 1.5kHz | 1 | 36 | 10 | 3240 |
| 14 | Modulation Correlation – Fast/High Band | *f<sub>m</sub>* > 12Hz, *f<sub>c</sub>* > 1.5kHz | 1 | 36 | 10 | 3240 |

The target statistics for the texture probe were sampled from a point on the noise-reference continuum. The reference texture for a trial had the statistics manipulated for a particular statistics class, and the statistics of the noise texture for all other classes. The target statistics for a particular probe stimulus were thus:

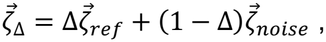

where 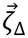 are the morph statistics, and Δ is the position of the morph statistics on the noise-reference continuum (between 0 and 1).

This updated version of the sound texture synthesis system enabled the generation of texture morphs that differed on a single statistics class dimension (Supplementary Figures 12–16). Because the different classes of texture statistics are not completely independent from each, varying one class of statistic can cause small changes in some of the other classes. We made accommodations to minimize these effects and ensure accurate statistical imposition. First, when the envelope correlation was the target class being manipulated, the modulation correlation statistics were not imposed (Supplementary Figure 14). Similarly, when the modulation correlation was the target class being manipulated, the envelope correlation statistics were not imposed (Supplementary Figure 16). Second, the division of the envelope mean statistics classes into high and low audio frequency bands caused audible artefacts caused by a sharp transition in gain at the crossover frequency boundary of *f* = 1.5kHz. To circumvent this issue, we applied a smooth raised cosine ramp to the 4 neighboring gain values for both the high and low bands (Supplementary Figure 13). Lastly, the imposition of the statics was complicated by the ordering of cochlear and modulation bands. During the stimulus generation process, we found that imposing the target statistics class last in the synthesis pipeline improved the convergence of the statistics. We, therefore, used a unique imposition order of the synthesis process for each statistics class. As an example, for the Envelope Mean low band we imposed the cochlear bands is descending order, while for the high band we imposed the cochlear bands in ascending order. Another example is the Modulation Power, where we imposed out of modulation band statistics in ascending order, while we imposed the target band afterwards in descending order (Supplementary Figure 15). We found this approached yielded the most statistically constrained synthetic stimuli for use in the behavioral experiments.

To verify that the statistical imposition was successful we measured the statistics in each class for probe and standard used in every trial. The statistics for each class were projected on the line between the reference and noise textures. As shown in Supplementary Figure 1, the synthesis was generally successful in two critical respects. First, the probe and standard differed much more in the manipulated statistic class than in any of the other classes. The unmanipulated classes that show substantial differences between the probe and standard were mostly limited to modulation bands adjacent to the manipulated modulation bands, which is to be expected given that the modulation filters overlap each other to some extent. Second, the unmanipulated statistics are generally close to the values for noise, as intended. The exceptions are when the reference is the envelope and modulation correlation, which had unconstrained parameters to accommodate the dependence between these statistic classes, as described above, and when the modulation power fast band is divided into high and low audio frequencies (because the full modulation power statistic class includes the frequency-specific subsets).

### Experimental models and subject details

Experiment 1 was run online with participants recruited using Prolific. Extensive research conducted in our laboratory has found that online data can generally match the quality of data collected in traditional laboratory settings(20, 46, 70-74) provided measures are taken to ensure standardized sound presentation and participant compliance (see below for a description of these steps for this experiment). Experiments 2 and 3 (originally described in an earlier publication (22)) were run in person, with participants recruited from a university job posting site and had self-reported normal hearing. Experiments were approved by the Committee on the Use of Humans as Experimental Subjects at the Massachusetts Institute of Technology. Participants completed the required consent form (overseen by the Committee on the Use of Humans as Experimental Subjects at the Massachusetts Institute of Technology) and were compensated with an hourly wage for their time.

### Sound presentation

### Experiment 1: Duration dependence of statistic discrimination thresholds

We asked participants to discriminate intervals of sound texture that varied in duration and differed in a particular statistic class. Trials were organized in an adaptive (2-down, 1-up) threshold experiment. Because textures operate in a high-dimensional statistical space, we defined a line in the space of statistics between a noise texture and a reference texture in order to render the discrimination task well-posed. The reference texture on a given adaptive block of trials was defined by the statistics in one of the 14 classes. The other statistic classes for the reference texture were set to those for pink noise, except where noted above in the texture stimuli synthesis section. The noise texture had the statistics of pink noise. The probe stimuli were generated from statistics sampled from different points along the noise-reference continuum, and thus varied in their perceptual similarity to the reference texture. The standard stimuli had the statistics of pink noise. The discrimination task required listeners to judge which of two intervals of sound texture, the standard or the probe, was more similar to the reference. The idea was that thresholds should improve with duration up to any limit on the extent over which averaging could occur (Figure 2d).

#### Stimuli

Stimuli were generated from statistics drawn from the line between a reference texture and a noise texture. The reference texture statistics are described in Table 1, and the noise texture had the statistics of pink noise. The 14 statistics classes included the cochlear envelope mean (in either high or low audio frequency bands), pair-wise correlation (in either high or low audio frequency bands), modulation power in one of four modulation rate bands (across all frequency bands), modulation power in the third modulation rate band and in either high or low audio frequency bands, and modulation correlation (in fast and slow modulation bands crossed with high and low audio frequency bands). We ran one experiments for each statistics class. The tested stimulus durations differed across the statistics classes with the goal of avoiding durations for which thresholds would be unmeasurable. Pilot experiments were used to set the minimum duration for each statistics class. Data were collected in two rounds. The first round tested the initial set of durations for each statistics class, and a second round tested an additional set of durations with the intention of better resolving the leveling off behavior of the threshold curves (Table 2). Across all classes, durations tested ranged from 18ms to 10s (Table 2).

**Table 2.** Experiment 1 interval durations. Durations ranged from 18ms to 10s. Durations included for each statistics class are marked with an x. Italicized durations denote second round of data collection. The number of interval durations ranges from 14 for the Envelope Mean and Modulation Power Fastest band, to 9 for the Modulation Correlation Slow band statistics classes.

|  | Statistics Class Name | Interval Durations |  |  |  |  |  |  |  |  |  |  |  |  |  |
|  |  | .018 | .040 | .089 | 0.20 | *0.30* | 0.45 | *0.67* | 1.00 | *1.50* | 2.24 | *3.34* | 5.00 | *7.78* | 10.0 |
|---|---|---|---|---|---|---|---|---|---|---|---|---|---|---|---|
| 1 | Envelope Mean – Low | X | X | X | X | X | X | X | X | X | X | X | X | X | X |
| 2 | Envelope Mean – High | X | X | X | X | X | X | X | X | X | X | X | X | X | X |
| 3 | Envelope Correlation – Low |  |  | X | X | X | X | X | X | X | X | X | X | X | X |
| 4 | Envelope Correlation – High |  | X | X | X | X | X | X | X | X | X | X | X | X | X |
| 5 | Modulation Power – Slowest |  |  |  | X |  | X |  | X | X | X | X | X | X | X |
| 6 | Modulation Power – Slow |  |  | X | X |  | X | X | X | X | X | X | X | X | X |
| 7 | Modulation Power – Fast |  | X | X | X |  | X | X | X | X | X | X | X | X | X |
| 8 | Modulation Power – Fast/Low |  | X | X | X |  | X | X | X | X | X | X | X | X | X |
| 9 | Modulation Power – Fast/High |  | X | X | X |  | X | X | X | X | X | X | X | X | X |
| 10 | Modulation Power – Fastest | X | X | X | X | X | X | X | X | X | X | X | X | X | X |
| 11 | Mod. Correlation – Slow/Low |  |  |  |  |  | X | X | X | X | X | X | X | X | X |
| 12 | Mod. Correlation – Slow/High |  |  |  |  |  | X | X | X | X | X | X | X | X | X |
| 13 | Mod. Correlation – Fast/Low |  |  | X | X | X | X | X | X | X | X | X | X | X | X |
| 14 | Mod. Correlation – Fast/High |  | X | X | X | X | X | X | X | X | X | X | X | X | X |

The standard had statistics of pink noise and the probe had statistics that varied on a logarithmic scale between the reference and pink noise. The probe statistics could be set to one of 12 points along this line. The 12 points included the reference (1) and noise (0); as a fraction of the reference position on this axis relative to the noise, the intermediate probe positions were located at 2^*−n*^, where *n ∈* [1 *⋯* 10] (i.e., 0.5, 0.25, 0.125…). Raised-cosine ramps of 10ms were applied to the beginning and end of each stimulus, with the exception of the 18ms duration conditions, which used a 5ms raised-cosine ramp. The inter-stimulus-interval was 400 ms. The sample rate was 20 kHz.

Stimuli were pre-generated. To avoid having the use the same standard or probe excerpts more than once during the experiment, we generated 200 exemplars of each possible standard-probe trial (defined by the probe statistics) for each statistic class and duration. With up to 14 durations, 12 probes, and 2 probe positions (first interval or second interval), there were 67,200 unique stimuli per statistics class experiment.

#### Procedure

To obtain discrimination thresholds for each statistics class, listeners performed an adaptive (2-down, 1-up) threshold experiment. The experiments were conducted in adaptive runs related to a particular interval duration and statistic class. In an experimental session, a participant completed one run for each of a set of durations for a statistic class. The order of runs was randomized within the session. In each run, participants performed a series of trials, each presenting standard and probe stimuli in random order. The participants were asked to judge which stimulus was most similar to the reference.

At the beginning of each adaptive run, participants listened to the reference and noise, for the purpose of familiarizing themselves with the statistical dimension along which discrimination would be performed. For statistics classes that were separated into high and low audio frequency ranges, the participants had the option to listen to a filtered version of the reference, that contained only the in-band signal (to help them understand the sound of the statistics class that would be manipulated in the experiment). This was achieved with either a high- or low-pass 5^th^ order Butterworth filter with a cutoff frequency of 1.5 kHz for the high and low band respectively. The filter was applied forwards and backwards to avoid phase distortions. The participants then listened to 2 example trials containing a standard-probe pair. The listeners were notified which interval contained the probe.

The adaptive runs followed a 2-down, 1-up procedure, whereby 2 consecutive correct responses would cause the probe statistics to move towards the noise, and 1 incorrect response would cause the probe statistics to move towards the reference. The adaptive runs always started with the probe statistics set to that of the reference (because this was the most the probe could differ from the standard). The adaptive run terminated after 8 reversals or if there were 3 incorrect responses when the probe was at the maximum (reference) value.

Prior to each experiment session, listeners completed a three-step procedure to help standardize audio presentation and ensure task comprehension. First, listeners heard a calibration noise and set their listening volume to a comfortable level. The calibration noise had the same rms value as the standard stimulus. Second, listeners performed a short experiment to help ensure they were wearing headphones (75). Third, listeners performed a training run, where the stimulus duration was 2.24 seconds. The structure of the training run was the same as the main experiment run.

For each adaptive run the threshold was obtained by averaging over the last four reversals (see Analysis and Statistics section). Participants completed between 2-4 adaptive runs per duration for a given statistics class, the thresholds estimates of which were averaged.

Data were collected in two rounds. In the first round, thresholds were measured for an initial set of durations for each of the 14 statistics class experiments (Table 2). In the second round, we measured thresholds for a new, non-overlapping set of durations for each statistic class (Table 2 – italics). The new durations were selected to sample the threshold curves more densely, with a focus on durations near and beyond the apparent asymptote of the threshold curve. The second round used the same stimuli and procedure as the first round and was conducted approximately 1 year after the first round. Participants from the first round were invited to return for a second round, and new participants were recruited to replace those who were unavailable. Some participants therefore took part in both rounds (Table 3). All participants, including returning ones, completed the same headphone check and training run and were subject to the same inclusion criteria. Data from the two rounds were combined for each statistics class.

**Table 3.** Participant information for Experiment 1. Table is divided into first round and second round of data collection. Participant information is reported for each individual statistics class experiment. An additional column in the Round 2 table shows the number of participants that overlap between data collection rounds.

| **Round 1 (R1)** | **Class** | **Name** | **Attempted** | **Included** |  | **Age mean** | **Age SD** | **Man** | **Woman** | **Other** | **Not reported** |
|---|---|---|---|---|---|---|---|---|---|---|---|
|  | 1 | Env. Mean Low | 210 | 70 |  | 39.0 | 12.0 | 35 | 35 | 0 | 0 |
|  | 2 | Env. Mean High | 124 | 70 |  | 37.5 | 11.2 | 39 | 31 | 0 | 0 |
|  | 3 | Env. Corr. Low | 82 | 41 |  | 36.7 | 11.4 | 21 | 20 | 0 | 0 |
|  | 4 | Env. Corr. High | 75 | 35 |  | 38.4 | 12.9 | 17 | 12 | 1 | 5 |
|  | 5 | Mod. Power Slowest | 102 | 58 |  | 39.8 | 11.8 | 26 | 30 | 2 | 0 |
|  | 6 | Mod. Power Slow | 89 | 61 |  | 38.4 | 12.1 | 33 | 28 | 0 | 0 |
|  | 7 | Mod. Power Fast | 81 | 59 |  | 39.6 | 12.4 | 28 | 30 | 1 | 0 |
|  | 8 | Mod. Power Fast/Low | 86 | 61 |  | 38.7 | 12.3 | 26 | 35 | 0 | 0 |
|  | 9 | Mod. Power Fast/High | 90 | 56 |  | 34.8 | 9.5 | 25 | 30 | 1 | 0 |
|  | 10 | Mod. Power Fastest | 87 | 59 |  | 37.1 | 13.6 | 36 | 22 | 1 | 0 |
|  | 11 | Mod. Corr. Slow/Low | 101 | 50 |  | 42.0 | 13.1 | 23 | 26 | 1 | 0 |
|  | 12 | Mod. Corr. Slow/High | 332 | 50 |  | 40.0 | 12.7 | 32 | 14 | 1 | 3 |
|  | 13 | Mod. Corr. Fast/Low | 83 | 55 |  | 36.9 | 12.6 | 36 | 18 | 1 | 0 |
|  | 14 | Mod. Corr. Fast/High | 75 | 51 |  | 39.0 | 13.4 | 32 | 18 | 1 | 0 |
| **Round 2 (R2)** | **Class** | **Name** | **Attempted** | **Included** | **Overlap w/ R1** | **Age mean** | **Age SD** | **Man** | **Woman** | **Other** | **Not reported** |
|  | 1 | Env. Mean Low | 90 | 70 | 30 | 40.5 | 11.8 | 34 | 35 | 0 | 1 |
|  | 2 | Env. Mean High | 89 | 72 | 28 | 41.2 | 11.6 | 36 | 36 | 0 | 0 |
|  | 3 | Env. Corr. Low | 45 | 41 | 21 | 40.4 | 13.5 | 18 | 23 | 0 | 0 |
|  | 4 | Env. Corr. High | 44 | 39 | 13 | 40.9 | 12.8 | 25 | 14 | 0 | 0 |
|  | 5 | Mod. Power Slowest | 68 | 58 | 17 | 39.4 | 10.5 | 33 | 21 | 3 | 1 |
|  | 6 | Mod. Power Slow | 70 | 61 | 35 | 42.1 | 12.8 | 33 | 28 | 0 | 0 |
|  | 7 | Mod. Power Fast | 67 | 59 | 27 | 39.7 | 13.4 | 24 | 33 | 2 | 0 |
|  | 8 | Mod. Power Fast/Low | 70 | 60 | 30 | 40.5 | 13.6 | 31 | 28 | 1 | 0 |
|  | 9 | Mod. Power Fast/High | 69 | 60 | 20 | 43.2 | 14.4 | 37 | 23 | 0 | 0 |
|  | 10 | Mod. Power Fastest | 64 | 58 | 35 | 43.0 | 14.3 | 37 | 20 | 1 | 0 |
|  | 11 | Mod. Corr. Slow/Low | 91 | 50 | 19 | 41.5 | 11.5 | 27 | 23 | 0 | 0 |
|  | 12 | Mod. Corr. Slow/High | 196 | 49 | 26 | 40.2 | 10.8 | 28 | 20 | 1 | 0 |
|  | 13 | Mod. Corr. Fast/Low | 70 | 57 | 24 | 39.1 | 12.5 | 27 | 30 | 0 | 0 |
|  | 14 | Mod. Corr. Fast/High | 54 | 51 | 21 | 41.1 | 14.0 | 31 | 20 | 0 | 0 |

##### Inclusion criteria

Participants that achieved at least 67% correct on the headphone check to continue to the training experiment. Participants were additionally required to complete their adaptive training run with a threshold value of less than 0.5 (or −3dB re: the reference) in order to proceed to the main experiment. Participants who finished the entire experiment for a given statistics class were invited to return to complete additional runs if their average threshold across durations was less than 0.5 (or −3dB).

#### Participants

1933 unique participants attempted Experiment 1 across both rounds of data collection. Of these, 1005 met the inclusion criteria in at least one of the 14 statistics classes. The mean age was 38.9 (SD 12.75); 509 were men, 470 were women, and 26 reported other or did not report. Of these 287 met the inclusion criteria in both rounds. Table 3 summarizes the participant information for the 14 statistics class experiments.

### Observer model

We created an observer model to quantify the effect of an integration window on texture discrimination. The model instantiated the hypothesis that stimuli are discriminated by comparing statistics computed by averaging functions of the sound signal over some temporal window. The model was stimulus-computable – it operated on the experimental stimuli waveforms.

The model (Figure 4a&b) measured texture statistics of the four experimental stimuli (reference, noise, standard, and probe) defining each trial of the experiment. The model measured statistics using an averaging window extending backwards in time for some duration, applied to the output of the auditory texture model described above. The input stimuli varied in duration from 18ms to 10s, but were zero padded to a duration of 12s (the non-zero part of the signal was placed 1s from the endpoint of the padded signal). Because the non-zero portion of the stimuli could be much shorter than the model filters’ impulse responses, the output response could be dominated by filter ringing caused by the onset and offset of this non-zero portion. This was particularly problematic for the modulation filters tuned to slow rates, which have particularly long impulse responses. However, this ringing was rather stereotyped, and its effects could be minimized by subtracting it from the model responses. We first measured the response caused by the stimulus onset and offset to random noise segments for the 14 experiment durations. We then subtracted the average filter ringing responses from the model subband outputs for an experimental stimulus. This ensured that the statistics measured at the different stages of the auditory texture model were not dominated by filter ringing.

The statistics were measured with averaging windows of different shapes. The windows were the concatenation of a rectangular segment with an exponentially decaying segment. We arrived at this window shape after observing that a purely rectangular window yielded a hard asymptote in threshold-vs-duration, and that the addition of an exponentially decaying tail yielded a soft asymptote that was more similar to some of the human threshold-vs-duration curves (Figure 3a).

The observer model input was obtained from measuring the input stimuli using the auditory texture model. Additive internal noise was applied to each measured statistic. The noise was independent and applied to the measured statistics for each class. To ensure the noise level was comparable across statistic classes, it was normalized by the distance between the reference and noise texture.

The model next compared the measured statistics of the standard and probe to the statistics of the reference texture. The standard and probe were generated from statistics drawn from the noise-reference continuum, but because the synthesis optimization procedure never perfectly imposed the statistics, and because the observer model computed statistics over finite windows, the measured statistics were displaced from the line to some extent. To determine which stimulus was closer to the reference, the statistics of the standard 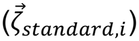 and probe 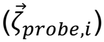 were projected onto the line between the statistics of the noise 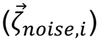, also measured from a 5s waveform) and reference 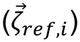 texture:

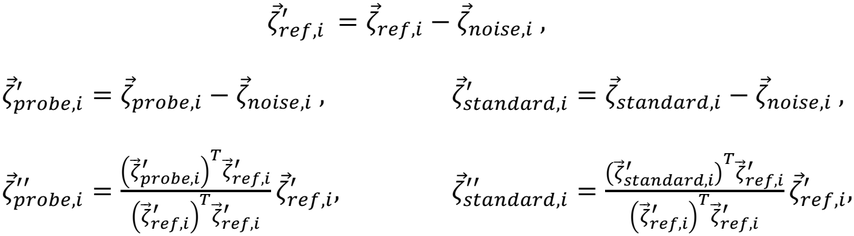

where *i* denotes the statistics class (envelope mean, pair-wise correlation, modulation power and modulation band correlation).

Because the different classes of statistic (envelope mean, pair-wise correlation; modulation power, and modulation correlation) can have different units, cover different ranges, or contain different numbers of statistics, the procedure described above was performed separately for each class. In addition, the standard and probe distances were normalized by the distance between the noise and reference for each statistics class,

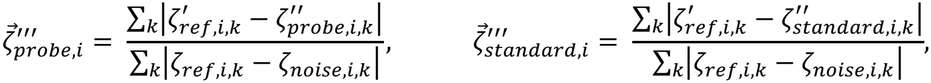

where *i* is the statistic class, *k* indexes over statistics within a class.

Next, a weighting was applied to the distances for each of the 12 statistic classes (these were the same classes manipulated in Experiment 1, except that we omitted the modulation band split into high and low audio frequencies, as these classes were redundant with the full modulation band). The weighting incorporated the statistic classes other than the one that was being varied. The weighting was included as a free parameter in the observer model as it seemed likely that human listeners might not be able to perfectly isolate the stimulus properties related to the particular reference stimulus for a trial. The target class was given a weight of w_t_, and the off-target classes each a weight of (1-w_t_)/13 such that the weights summed to 1.

Finally, the weighted distances were then summed across classes as follows:

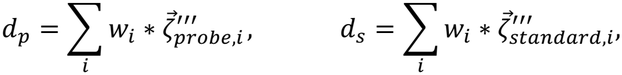

where *d* is the distance to the reference texture statistics 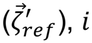 is the statistic class. The model then chose the smaller of the two distances *min*{*d*_*p*_,*d*_*s*_}.

To obtain threshold curves, we fit psychometric functions (two-parameter Weibull function) to the observer model responses. We then calculated the 70.7% correct point (70.7% corresponds to the 2-down, 1-up adaptive procedure(76)).

### Model fitting to human data

The free parameters in the observer model were fit to human data using a grid search. The free parameters comprised the two width parameters of the integration window (the width of the rectangle and the decay constant of the exponential tail), the level of internal noise, and the weighting on the target statistic classes. The rectangle width could take on one of 9 values between 0.35s and 4s and the exponential decay constant could take on one of 9 values between 0.1s and 4s. In addition, there was a 10s rectangular window with no exponential tail. The target statistic weight could take on 100 different values (linearly spaced from 0.01 to 1). The internal noise could take on 10 different values (linearly spaced from 0 to 2.25, in units of the noise-reference distance).

Model thresholds were measured for each window duration, target weighting, and noise level. This created a grid we could search to find the model parameters that minimized the squared error between model and human thresholds. The integration window parameters and the statistic weighting were optimized separately for each statistics class. The internal noise parameter was shared across statistic classes, and so was jointly optimized. This was accomplished by first finding the noise level that minimized the human-model error averaged across statistic classes (with the integration window parameters and statistic weighting allowed to freely vary for each class). The noise was then fixed to this level for all statistic classes, and the integration window and statistic weighting were optimized for each class. This procedure was performed for each of a set of splits of human participants, each time estimating the best-fitting model parameters from a train split, and then measuring human-model error from the test split. Model comparisons were performed using the human-model error from the test splits.

### Experiment 2: Texture duration experiment

The human listener data from Experiment 2 were previously published (22) (as Experiment 6 of that previous paper). As in Experiment 1, listeners discriminated textures whose statistics were points along a noise-reference texture continuum. Unlike Experiment 1, the reference textures used in Experiment 2 were defined by the entire set of textures statistics (i.e. every texture statistics class) for a real-world texture, and the noise texture was based on the average statistics of a set of real-world textures. Thus, the textures that were discriminated varied simultaneously in all statistics classes between the noise and reference texture. The other difference was that stimuli for Experiments 2 and 3 were generated using a subset of the texture statistics from the texture model (as was common in previous texture synthesis work, which found that statistics could be subsampled without much effect on the realism of the resulting synthetic textures). In other respects, the stimulus generation was the same as for Experiment 1. See original publication (22) for detailed description. The experiment procedure differed mainly is using the method of constant stimuli, in which performance for a fixed statistical difference was estimated for different stimulus durations.

#### Stimuli

The reference textures were defined by statistics measured from one of 20 real-world texture recordings (Supplementary Table 1). The noise texture was defined by statistics averaged across 50 real-world texture recordings (Supplementary Table 2) except that the cochlear envelope mean statistics were set to those for the reference (in order for the noise and reference textures to be spectrally matched). The measured statistics comprised the mean, coefficient of variation, skewness, and kurtosis of the cochlear envelopes, pair-wise correlations across cochlear envelopes, the power from a set of modulation filters, and pair-wise correlations across modulation bands. The first stimulus on a trial (the standard) was either 1.5s or 3s in duration, and was generated from statistics drawn from the midpoint of the noise-reference continuum. The duration of the standard did not qualitatively alter performance, and so for the analysis of Figure 8 we pooled the data across the two durations. The second stimulus on a trial (the probe) varied in duration (either 0.2, 0.45, 1, 2.2, 5, 7.5-s) and had statistics set to either the 25% or 75% point on the noise-reference continuum. The inter-stimulus-interval was 250 ms.

#### Procedure

Trials were blocked by the reference texture and the duration of the standard. Each block consisted of 12 trials: one for each of the 6 probe durations at each of the two probe statistic positions. Trials were randomly ordered within blocks, and the block order was random subject to the constraint that two blocks from the same reference texture never happened consecutively. The standard and probe stimuli for a trial were randomly selected from within 10-s synthetic exemplars with statistics at the appropriate values.

The experiment consisted of 480 trials separated into 40 blocks of 12 trials, each based around a particular reference texture and standard duration (20 x 2 = 40). Participants completed the experiment in sections of 120 trials.

The task was to select the stimulus that was most similar to the reference texture. Participants again had the option to listen to the reference or noise at any point during the block, to refresh their memory. Participants were informed that the probe stimulus would vary in duration from trial to trial.

Prior to beginning the experiment, participants completed a practice session consisting of 6 blocks (six reference textures) of 6 trials intended to familiarize listeners with the texture discrimination task. The reference textures for this practice session were recordings of bees, sparrows, shaking coins, swamp insects, rain, and a campfire. The first stimulus always had statistics at the midpoint between the reference and noise, and the second stimulus had statistics drawn from one of six positions (0, 0.25, 0.4, 0.6, 0.75, 1 on the continuum from the noise to the reference). Both stimuli were 2s in duration. Feedback was given following each trial.

#### Participants

Twenty-five participants completed the experiment. We excluded the data from poorly-performing participants with an inclusion criterion that was neutral with respect to the hypotheses: we analyzed only those participants that achieved at least 65% correct across all trials. Fifteen participants met the inclusion criterion (8 female, mean age = 25.3, SD = 4.8).

### Experiment 3: Effect of texture variability – texture duration experiment

The human data from this experiment was previously published (22) (as Experiment 8 of that previous paper). Listeners again discriminated textures whose statistics were points along a noise-reference texture continuum. The procedure was the same as Experiment 2 except that the reference textures were selected based on stationarity as described below.

#### Stimuli

20 reference textures were used, divided into two groups: 10 more variable textures and 10 less variable textures (Supplementary Table 3). The textures were selected by measuring the standard deviation of the texture statistics across 1s windows in a large set of textures and choosing the textures that had the highest and lowest variability. Stimuli were again generated from statistics drawn from the line between the reference and noise textures. The first stimulus on a trial (the standard) was 2s in duration, and was generated from statistics drawn from the midpoint of the mean-reference continuum. The second stimulus on a trial (the probe) varied in duration (either 0.2, 0.45, 1, 2.2, 5, 7.5-s) and had statistics set to either the 25% or 75% point on the mean-reference continuum. The inter-stimulus-interval was 250 ms.

#### Procedure

The procedure was identical to that of Experiment 2 with the exception that there was a single duration for the standard stimulus, such that the experiment consisted of 240 trials in total (20 blocks of 12 trials, grouped into two 120 trial sections). Prior to beginning the experiment, participants completed a practice session with the same procedure described for Experiment 2.

#### Participants

Fourteen participants completed the experiment. Twelve participants met the inclusion criterion, which was the same as that for Experiment 2 (9 female, mean age = 27.4, SD = 4.2).

### Power analysis to determine sample size

We determined sample sizes for Experiment 1 by estimating the number of participants required to detect a difference between statistic class threshold curves. We leveraged the observer model to estimate integration windows from the human data, fitting the model to the human data. We used a slightly earlier version of the observer model for this purpose (that differed from the model described here in having linearly decaying tails rather than exponentially decaying tails). To derive a window duration from the observer model window, we numerically integrated the area under the window curve using a trapezoidal rule. We sought to collect enough data that the 95% confidence interval on the window duration would be less than 1.5*x* the estimated window duration. We collected several rounds of data, each time estimating the confidence intervals (via bootstrap over participants) and determining if data collection should continue. We ended data collection with participant numbers that spanned N = 35 to 70, depending on the statistic class.

### Analysis and Statistics

#### Experiment 1, Human results

We obtained threshold measurements for statistic classes across a range of durations. For each adaptive run, we averaged the last 4 reversals to obtain the threshold value. The threshold value was first averaged within participants across runs, yielding a single individual participant threshold for each duration for each statistics class. We then averaged across participants to obtain a mean threshold. Error bars on the mean thresholds were obtained by measuring 95% confidence intervals on bootstraps across participants (10,000 samples).

To test whether thresholds improved with duration, for each statistic class we computed a repeated-measures F statistic across all tested durations and created a null distribution by permuting duration labels within each participant (10,000 permutation). p-values were Holm corrected across the 14 classes.

To test for the presence of an asymptote in the threshold-vs-duration curve, we split the durations tested for each statistic class into shorter and long halves. For each participant, we computed the slope of their threshold vs duration over each half (by fitting a line) and compared the slopes with a paired sign-flip permutation test (10,000). The results of this test were Holm corrected across the 14 classes.

To evaluate whether the threshold curves differed in the duration at which they leveled off, we min/max normalized the curves over the duration range for each statistics class (Figure 3b). We verified that statistical significance of the subsequent test was similar for alternative normalizations in which the short durations that were not tested for some statistic classes were given thresholds equal to the reference statistics – the worst they could possibly be – or to the worst threshold value for that statistic (typically the threshold for the shortest duration tested). For each participant, we averaged the normalized thresholds over durations (including only the durations for which all classes were tested; 0.45-10s, excluding .67s as it was not tested for the Slowest Modulation Power statistic class) and compared these average thresholds across classes with Welch’s F. The rationale was that differences in the leveling-off point would be reflected in the mean threshold given that the threshold curves were min-max normalized. P values were obtained from a permutation test (permuting the thresholds at each duration across statistic classes, and re-estimating the F statistic).

To compare the threshold curves between high and low audio frequency ranges and fast and low modulation rate ranges (Figure 6), we tested whether the shape of the curves differed between statistics classes using a non-parametric mixed-design ANOVA, computed over durations shared by the compared classes. Statistical significance was evaluated via a null distribution created by permuting class labels across participants (10,000) and p-values were Holm corrected across the 8 comparisons.

#### Experiment 1, Model results

The fit for different model classes was compared between Hypothesis 1 vs. 3 and Hypothesis 2 vs. 3 using a Wilcoxon sign-rank test over the median model for each statistic class. The median was calculated across 10,000 human threshold data splits. For each split, the train split was used to select the best-fitting model parameters, and the model error was then calculated from the test split using those parameters.

#### Experiment 2-3, Inflection points

To evaluate the asymptote in performance for the texture discrimination task, we fit a piecewise linear function (“elbow function” (34)) consisting of a first portion of variable slope and a second portion that was flat. The functions were parameterized by the performance at the first probe duration, the slope of the initial portion and the position of the elbow connecting the sloping and flat portions. The inflection point was taken as the position of the elbow connecting the sloping and flat portions. When fitting the elbow function the elbow position was allowed to occur at any point between the shortest and longest morph duration. The function fits minimized the mean squared error between the fitted function and the data.

#### Experiment 2-3, Model results

Model results were obtained with the observer model described above, with the statistic weighting set to weight each statistic class equally, and with no internal noise. Decision noise was included in the model to match the average performance between the model and humans. We estimated confidence intervals on the model inflection point by bootstrap (10,000 samples), bootstrapping across trials. For every bootstrap iteration, a set of trials (equal in number to the total number of trials simulated by the model) was sampled with replacement. We again fit a piecewise linear function to the resulting data and estimated a confidence interval from the resulting distribution of the inflection point.

#### Experiment 2-3, significance values for Human and Model results

Statistical significance for comparisons of the difference in inflection point in different conditions were estimated by comparing the fitted inflection point for one condition to the bootstrap distribution of the inflection point for the other condition. To be conservative, we took the condition whose bootstrap distribution had the larger variance as the null distribution, and compared the other condition to it. Statistical significance was obtained by fitting a Gaussian to the bootstrap distribution and then computing the p-value from the Gaussian (this allows estimation of the significance of values in the tail of the bootstrap distribution where there are not enough samples to reliably estimate the p-value from the histogram alone (77)).

---

**SI Figure 1.**
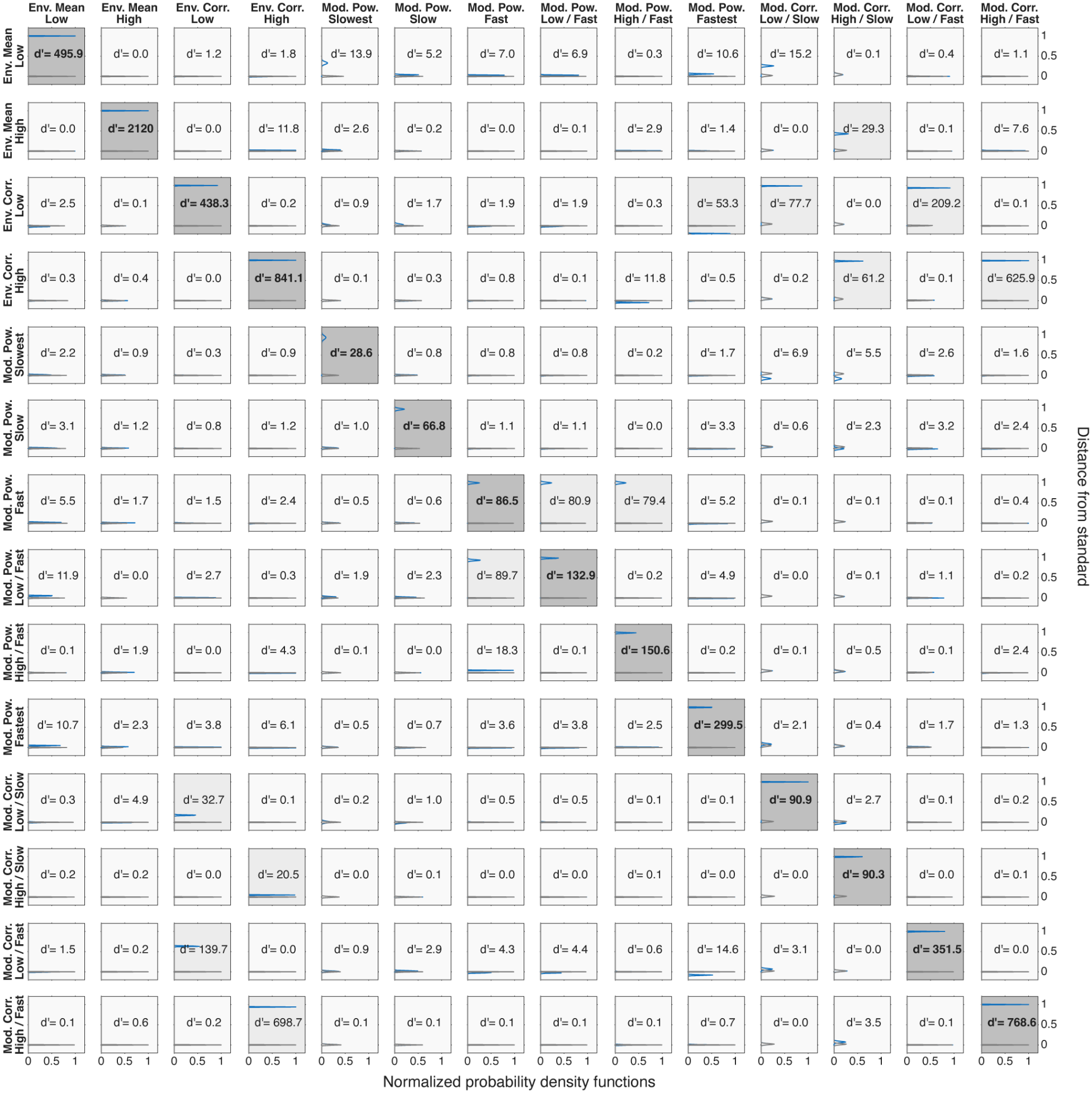
Statistics measured from probe and standard stimuli used in Experiment 1. Columns correspond to the 14 statistic-class sub-experiments. Each sub-plot shows the histogram of probe and standard distances computed by the observer model for each statistic class, using the 10 second stimulus duration with the probe positioned at the Reference texture statistics for each statistics class (and with the standard positioned at the Noise statistics, as it always was in the experiments in the experiments). Blue and gray lines plot Gaussian distributions fit to histograms for the probe and standard, respectively. d’ values were computed from the means and standard deviations of the fitted Gaussians. The probe and standard distances show that the statistical imposition generally worked as intended. First, the probe and standard are most strongly differentiated by the statistic class being manipulated (along the diagonal). Second, the statistics are close to the values for noise for most other classes, as intended.

**SI Figure 2.**
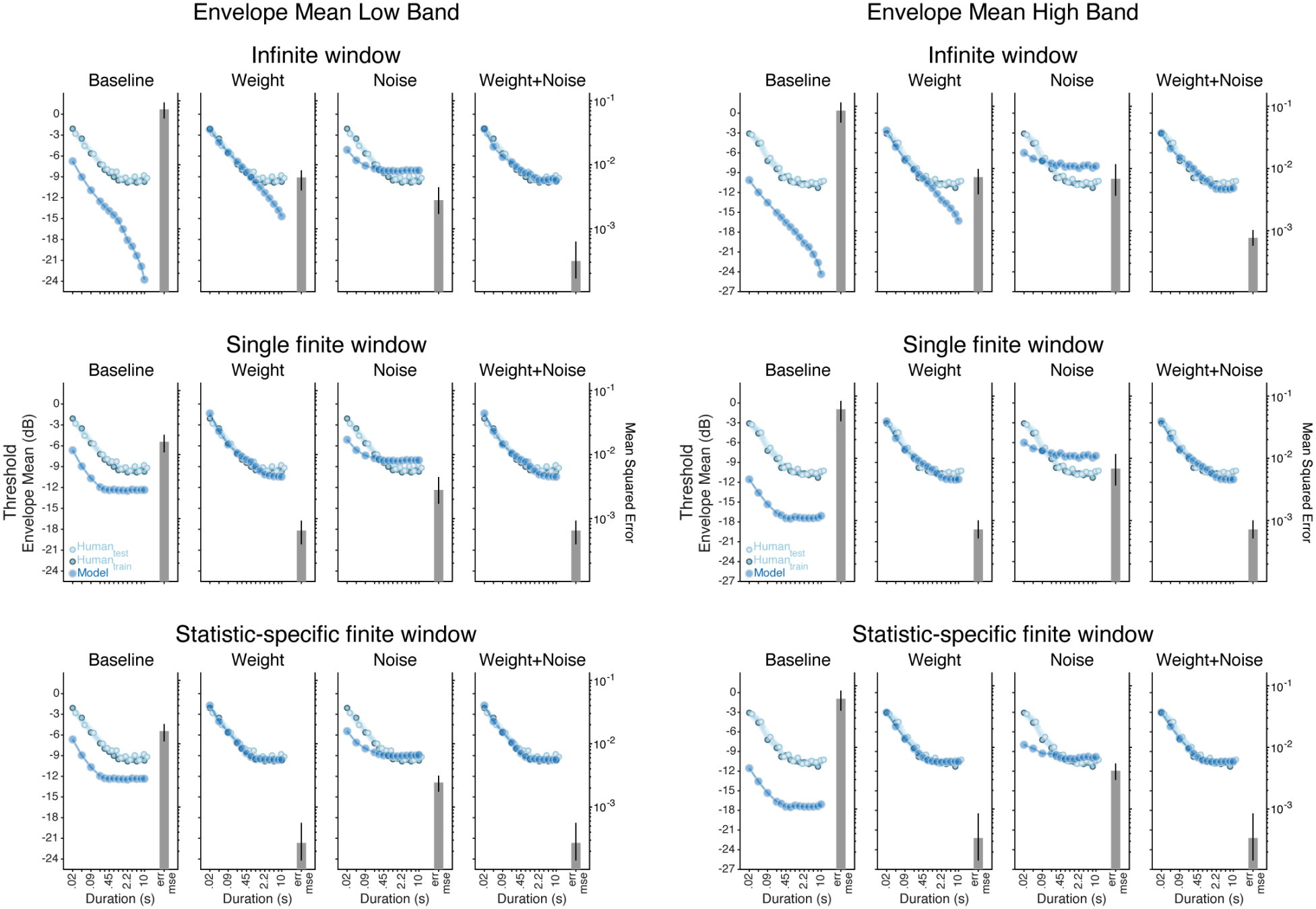
Results of twelve observer model variants for experiments manipulating the Envelope Mean low (left) and high (right) band statistics classes. For each group of twelve subplots, the first row corresponds to Hypothesis 1, for which averaging occurs over the entire stimulus duration. The second row corresponds to Hypothesis 2, for which averaging uses a single window duration, fit across all 14 statistics classes. The third row corresponds to Hypothesis 3, for which averaging uses a statistics-specific averaging window, fit independently for each statistics class. First column: results for the window-only model condition. Second column: results for the model condition with window and weighting. Third column: results for the window and additive internal noise model condition. Fourth column: results for the model condition where all three model parameters were fit. The model was fit to split-halves of the data; for each split, a grid search was performed on the mean of the first half of the data and the error was computed on the mean of the second half of the data. The human and model threshold curves are shown for the split with the median squared error across 1,000 random splits. The bars show the mean squared error across 1,000 random splits. The error bars show 95% confidence intervals computed on log-transformed errors.

**SI Figure 3.**
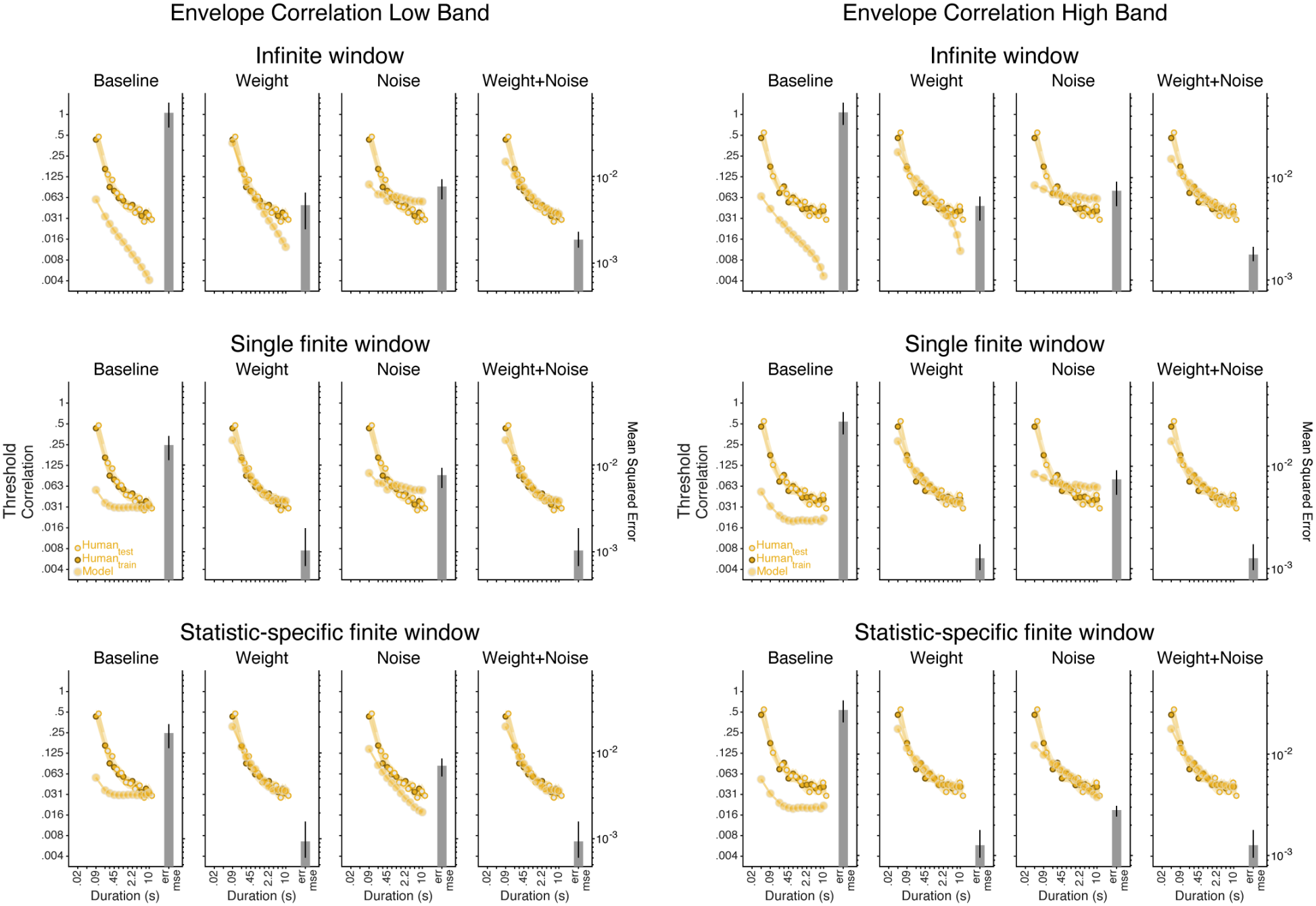
Results of twelve observer model variants for experiments manipulating the Envelope Correlation low (left) and high (right) band statistics classes. The figure has the same structure and analysis as SI Figure 2.

**SI Figure 4.**
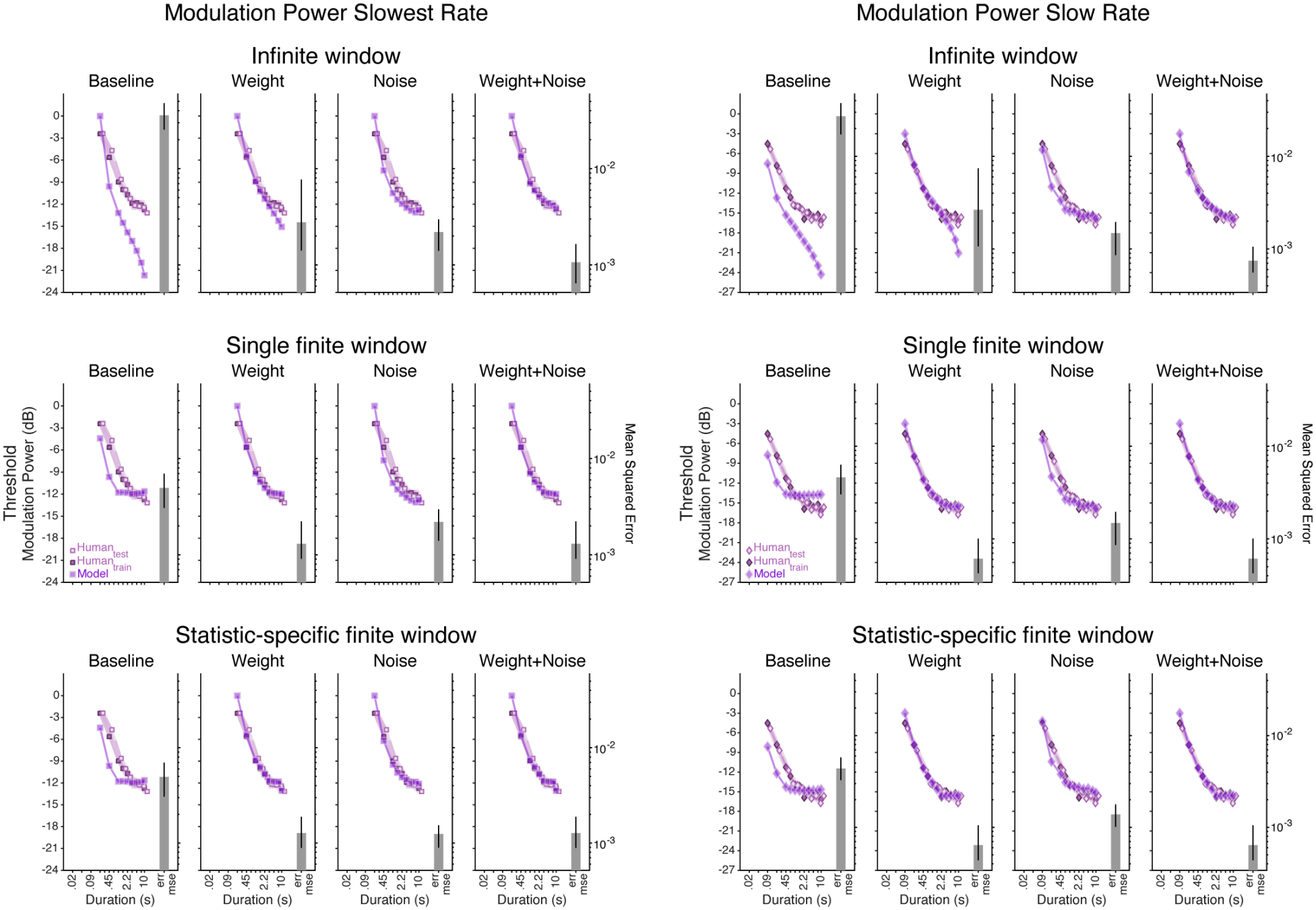
Results of twelve observer model variants for experiments manipulating the Modulation Power slowest (left) and slow (right) band statistics classes. The figure has the same structure and analysis as SI Figure 2.

**SI Figure 5.**
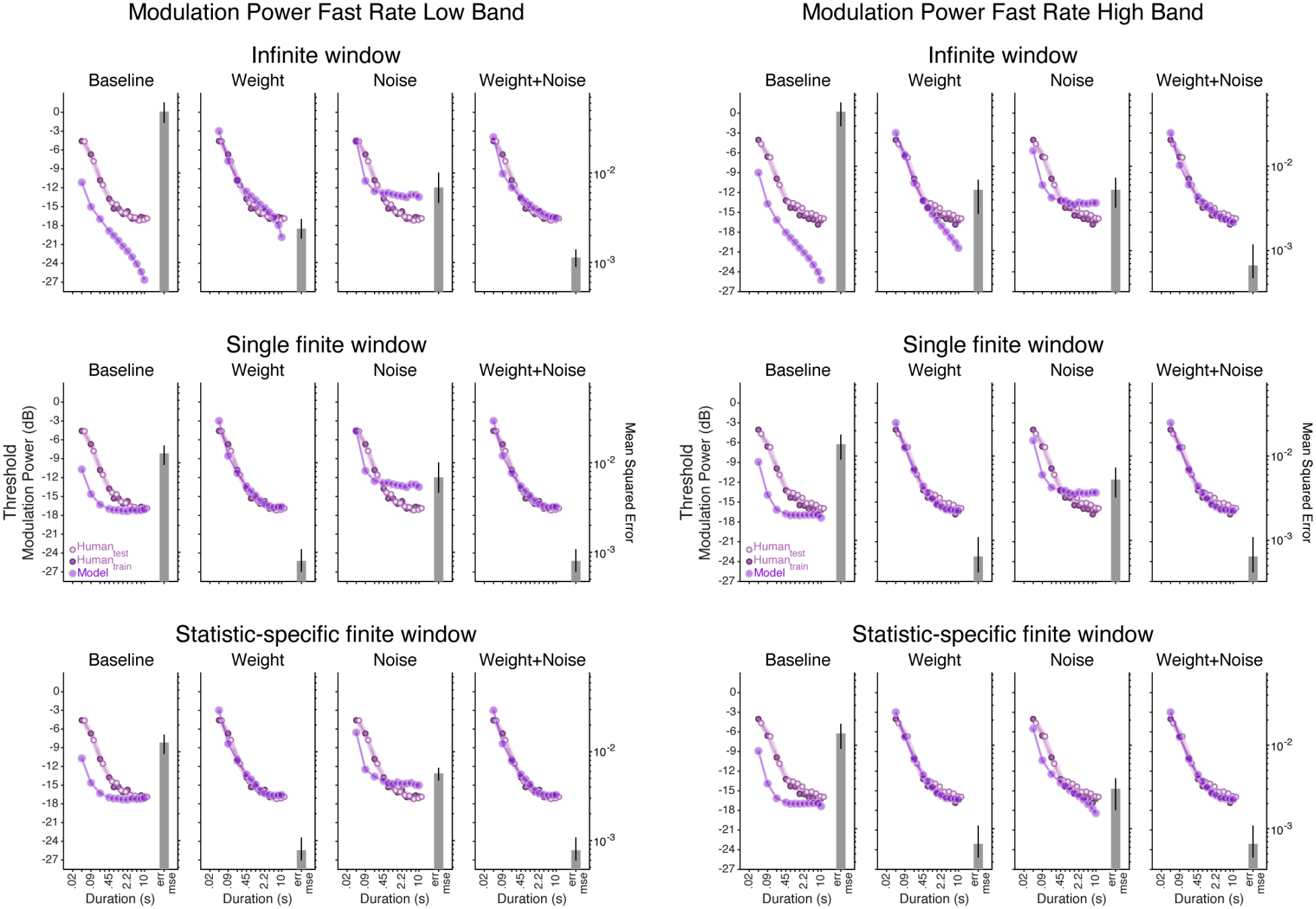
Results of twelve observer model variants for experiments manipulating the Modulation Power fast/low (left) and fast/high (right) band statistics classes. The figure has the same structure and analysis as SI Figure 2.

**SI Figure 6.**
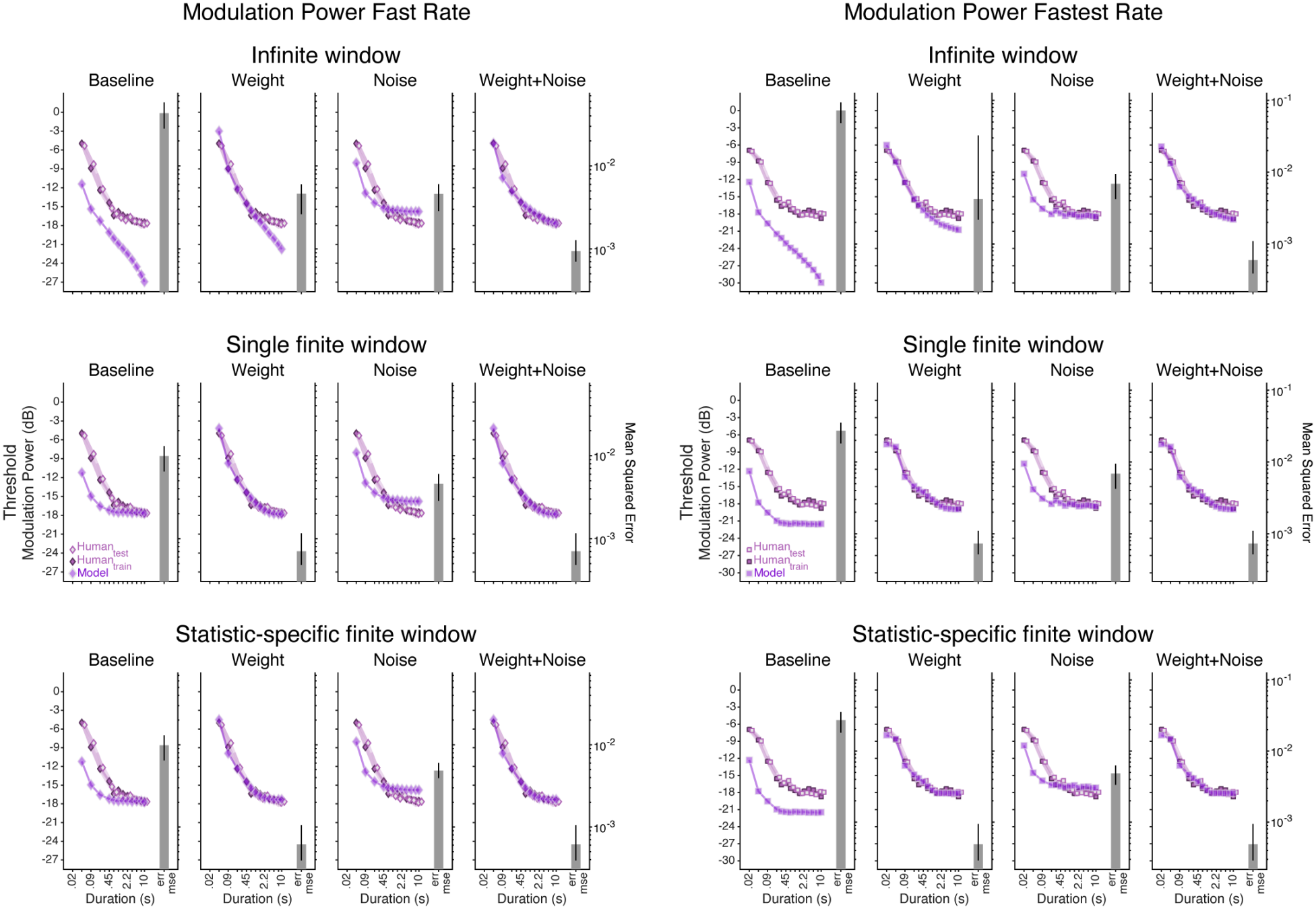
Results of twelve observer model variants for experiments manipulating the Modulation Power fast (left) and fastest (right) band statistics classes. The figure has the same structure and analysis as SI Figure 2.

**SI Figure 7.**
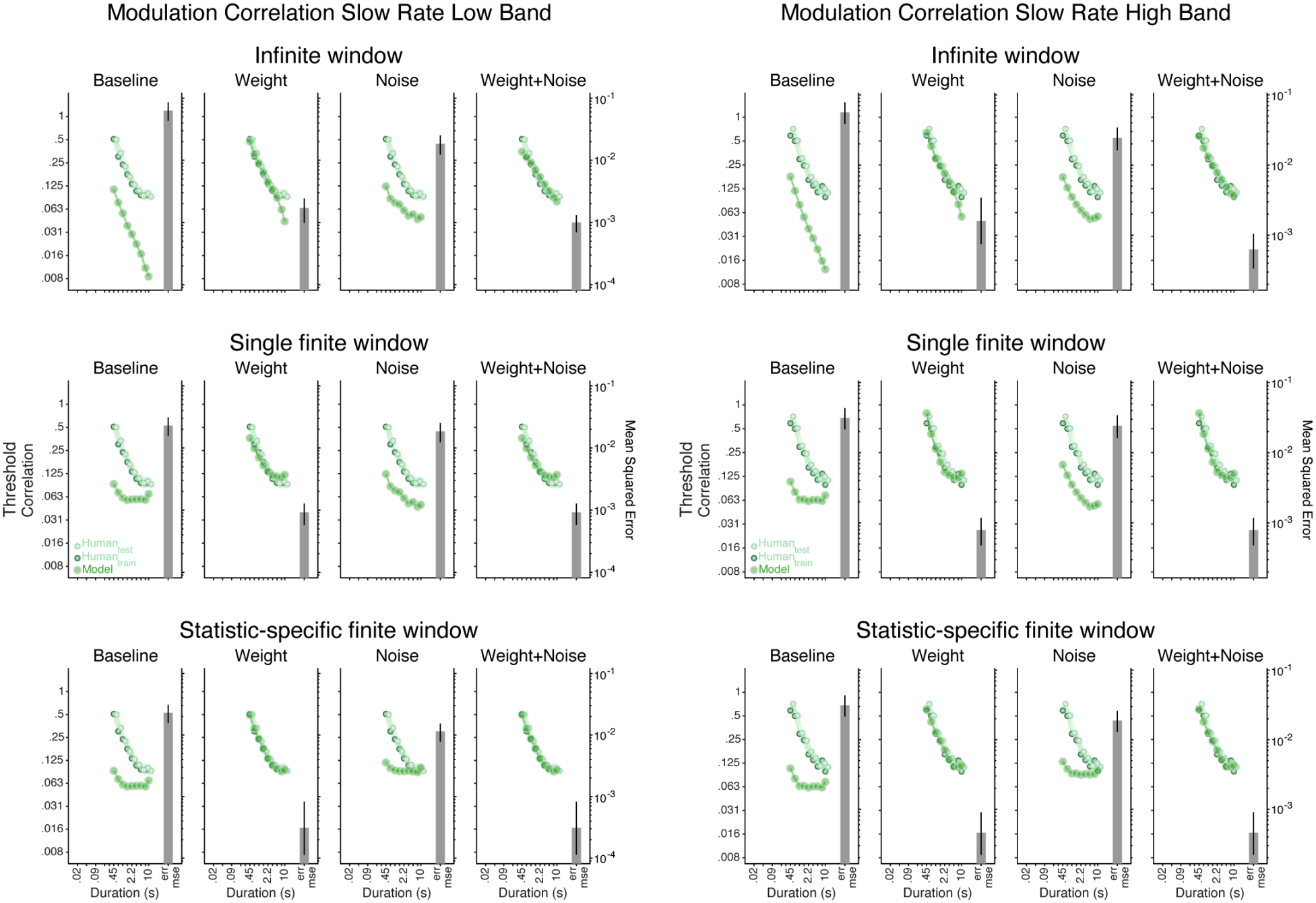
Results of twelve observer model variants for experiments manipulating the Modulation Correlation slow/low (left) and slow/high (right) band statistics classes. The figure has the same structure and analysis as SI Figure 2.

**SI Figure 8.**
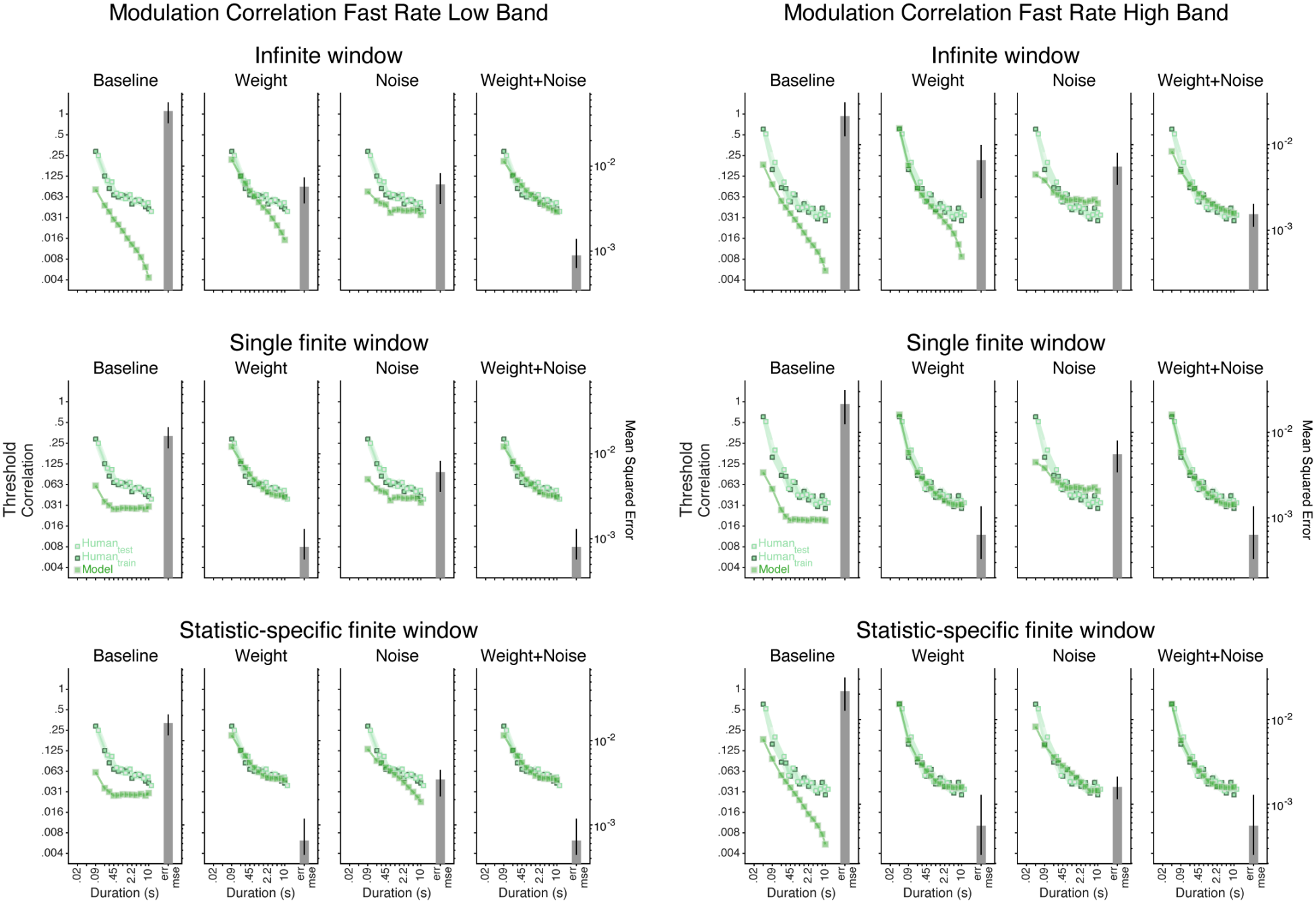
Results of twelve observer model variants for experiments manipulating the Modulation Correlation fast/low (left) and fast/high (right) band statistics classes. The figure has the same structure and analysis as SI Figure 2.

**SI Figure 9.**
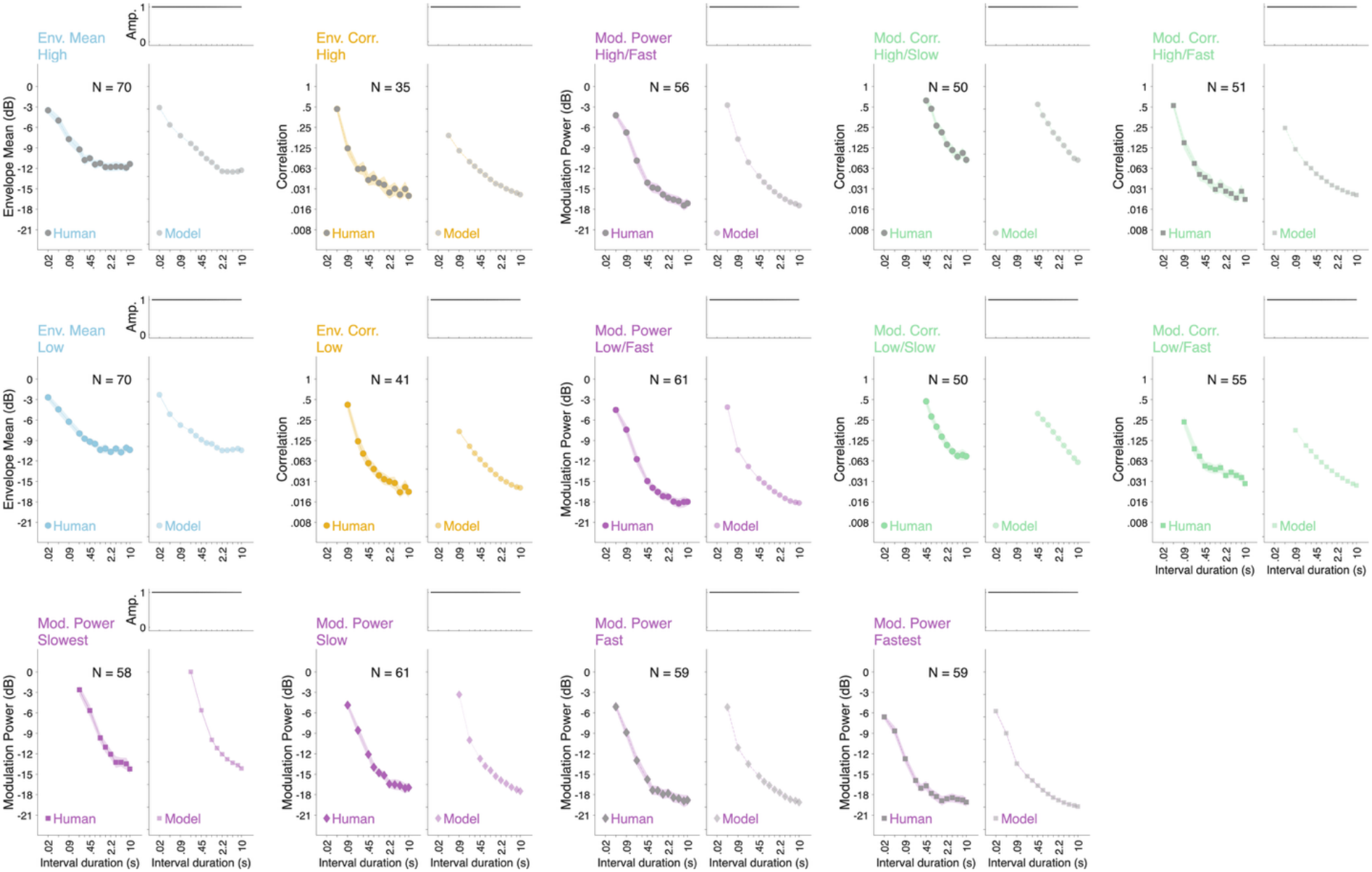
Human and observer model threshold curves, model with infinite averaging window. The human-model pairs of subplots span the 14 statistics classes. The left plot of the pair shows the human threshold curve (same as Figure 3a). The right plot of the pair shows the observer model threshold for a window duration that extends over the full range of the stimulus duration, up to 10s (infinite window – Hypothesis 1). The inset above each model plot shows the window shape. In this case, the window extends over the entire duration of the stimulus (10 seconds).

**SI Figure 10.**
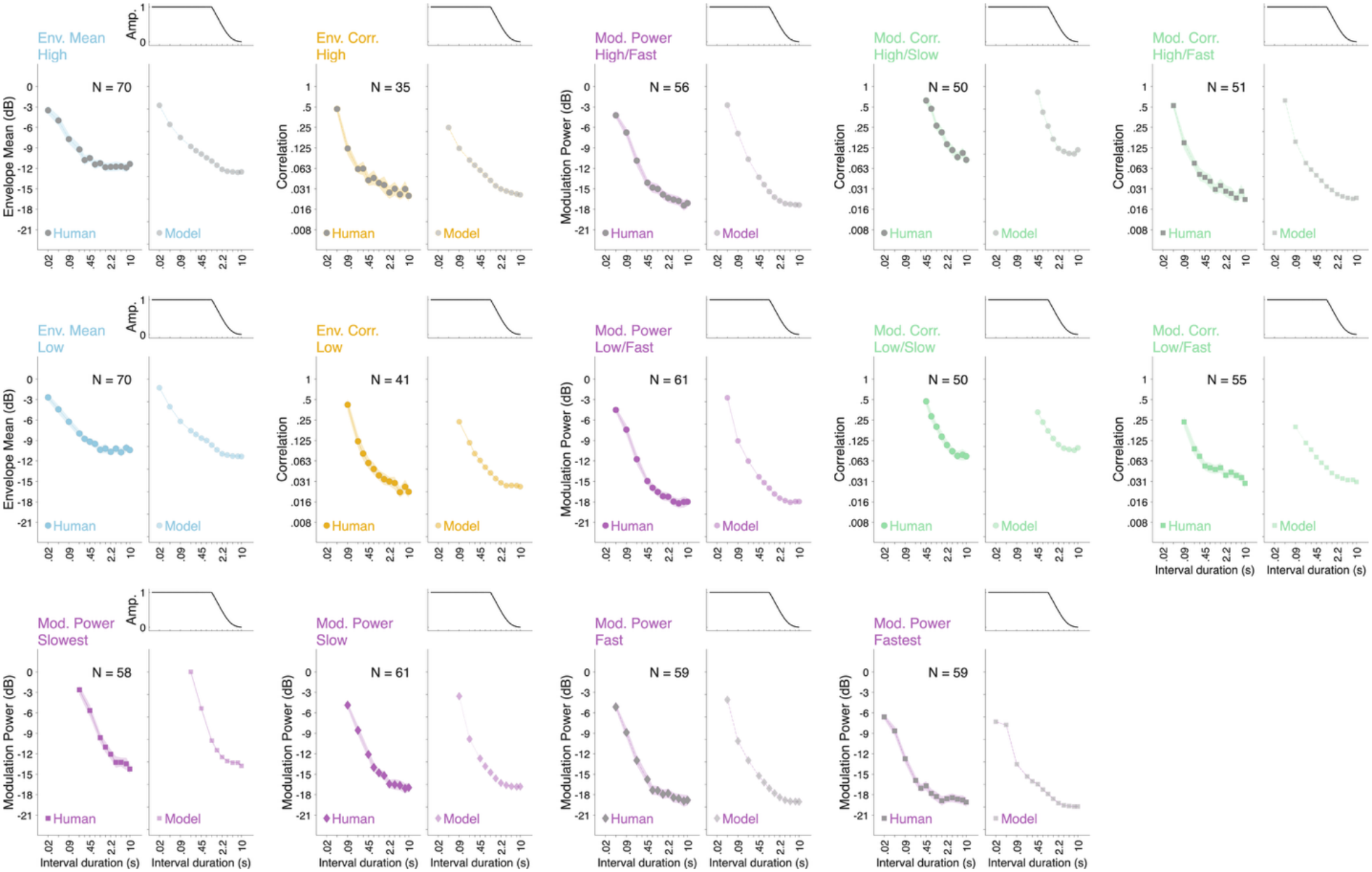
Human and observer model threshold curves, model with single averaging window. The human-model pairs of subplots span the 14 statistics classes. The left plot of the pair shows the human threshold curve (same as Figure 3a). The right plot of the pair shows the observer model threshold for a window duration that is fit jointly across all statistics classes (single window – Hypothesis 2). The inset above each model plot shows the window shape. In this case, the window extends over the range of the stimulus durations up to 1 second and then has a modest exponential tail.

**SI Figure 11.**
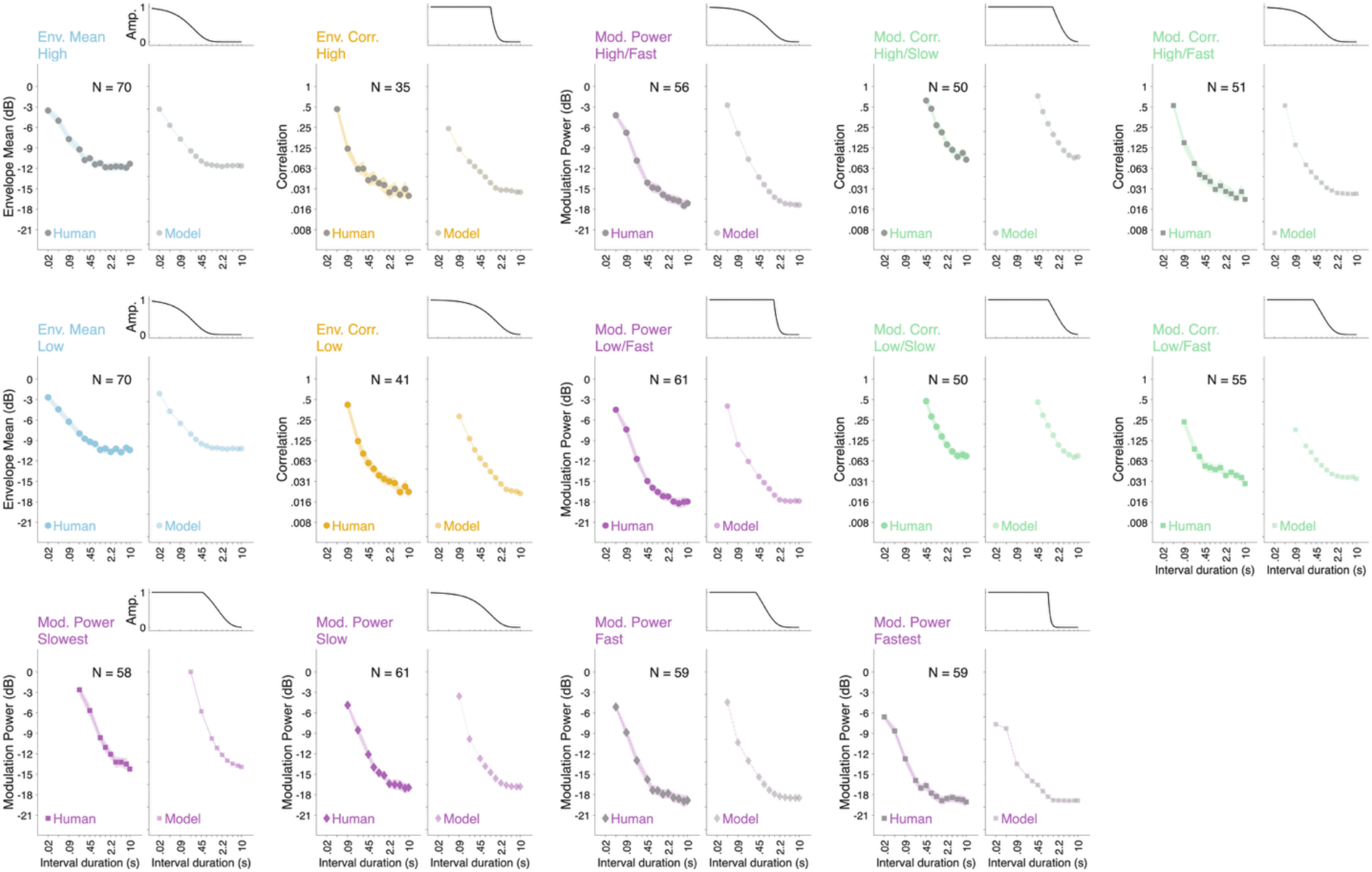
Human and observer model threshold curves, model with statistics-specific averaging window. The human-model pairs of subplots span the 14 statistics classes. The left plot of the pair shows the human threshold curves (same as Figure 3a). The right plot of the pair shows the observer model threshold for a window duration that is fit individually for each statistics class (statistics-specific window – Hypothesis 3). The inset above each model plot shows the window shape. In this case, the fitted window durations range from a few hundred milliseconds for the Envelope Mean statistics classes to several seconds for the slow modulation statistics classes. In addition, the shape of the exponential decay varies across statistics classes, capturing a range from hard to soft asymptotes.

**SI Figure 12.**
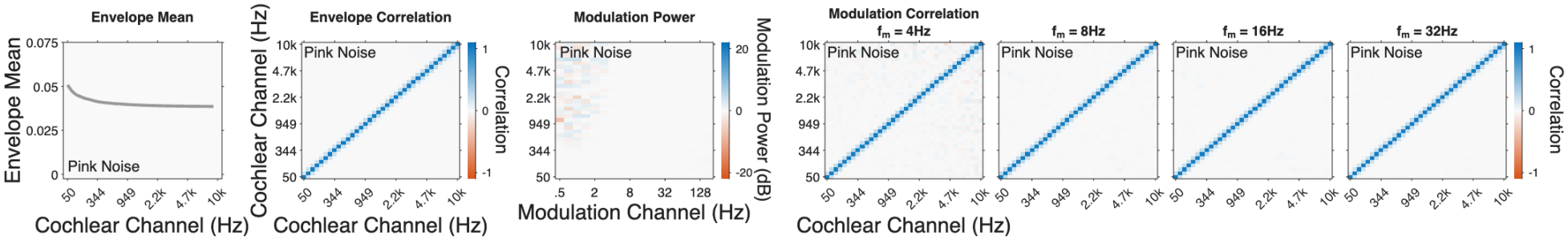
Sound texture statistics for pink noise. The first three columns show the Envelope Mean, Envelope Correlation, and Modulation Power statistics. The last four columns show 4 of the 19 Modulation Correlation band statistics, where the modulation band is denoted in the subplot panel. The modulation power statistics are plotted relative to a pink noise sample.

**SI Figure 13.**
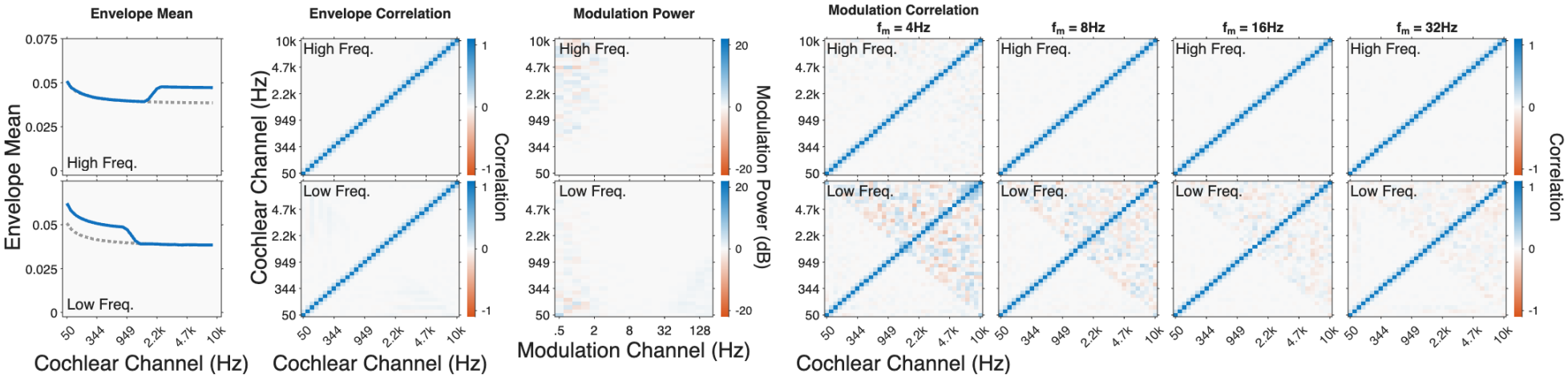
Sound texture statistics for Envelope Mean statistic class reference signals. The first and second rows show statistics for the high and low bands, respectively.

**SI Figure 14.**
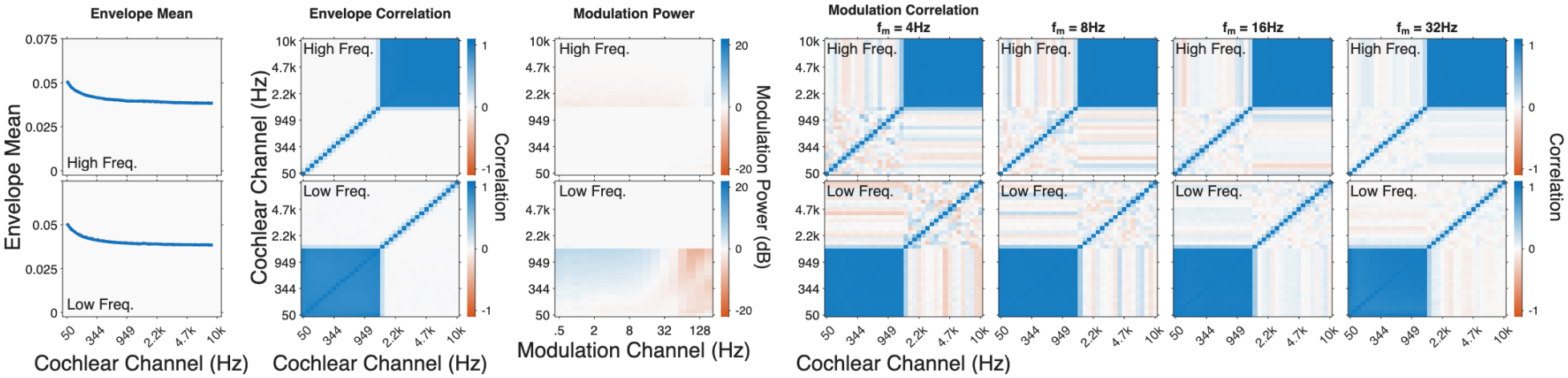
Sound texture statistics for Envelope Correlation statistic class reference signals. The first and second rows show the high and low bands, respectively. Two things are notable about these statistics classes. First, the envelope correlation statistics and modulation correlation statistics represent overlapping sound texture properties. Note that the modulation correlation statistics were not constrained in the synthesis of the envelope correlation statistics class stimuli, but differ between the two reference stimuli. Second, the modulation power statistics differ between the two reference stimuli. Specifically, the envelope correlation low band appears to contain more low-frequency, slow-rate modulations compared to the envelope correlation high band.

**SI Figure 15.**
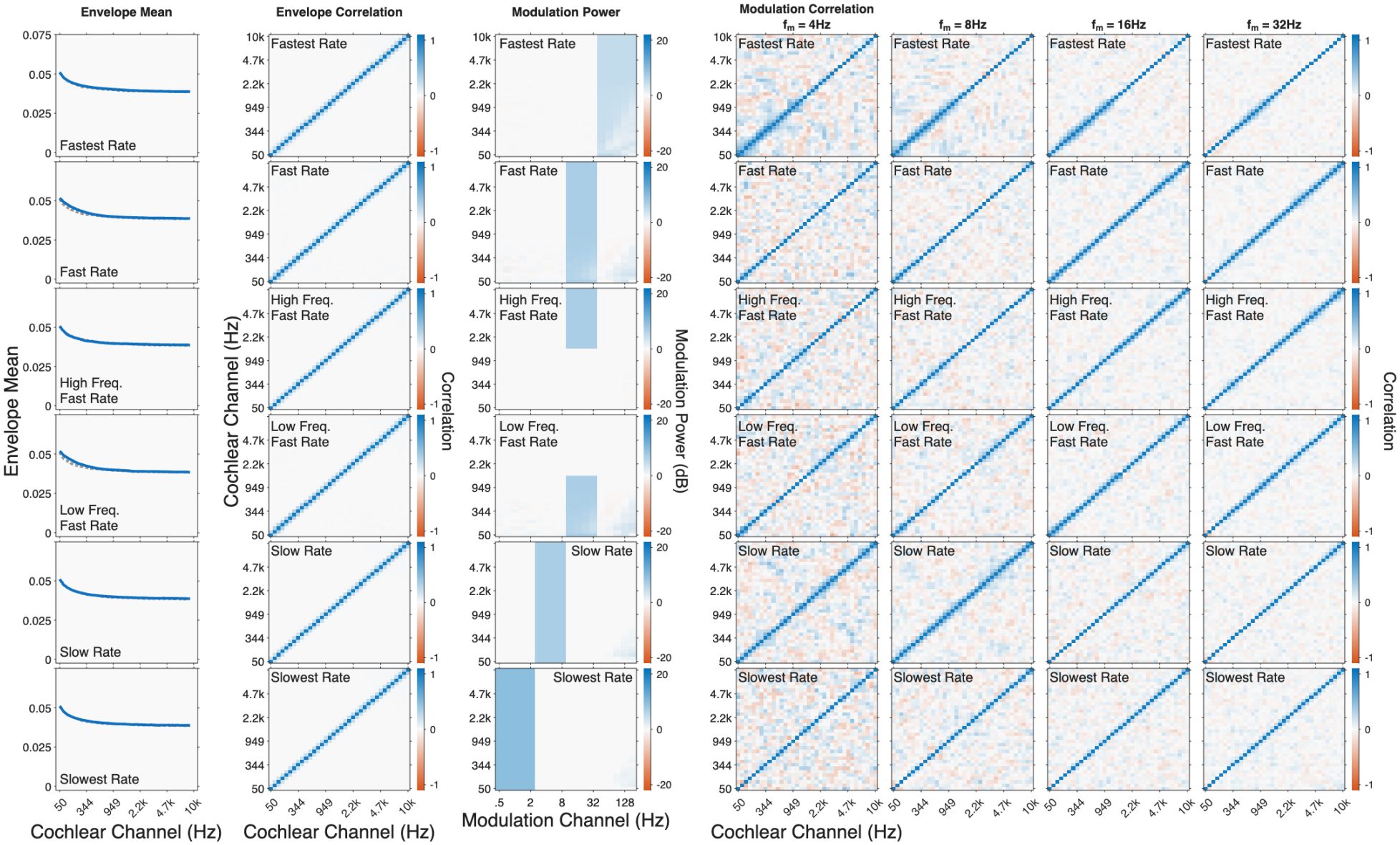
Sound texture statistics for Modulation Power statistic class reference signals. The rows correspond to the modulation bands from fastest (top) to slowest (bottom). The modulation power statistic is higher for the within-band signal versus the out of band signal, as intended.

**SI Figure 16.**
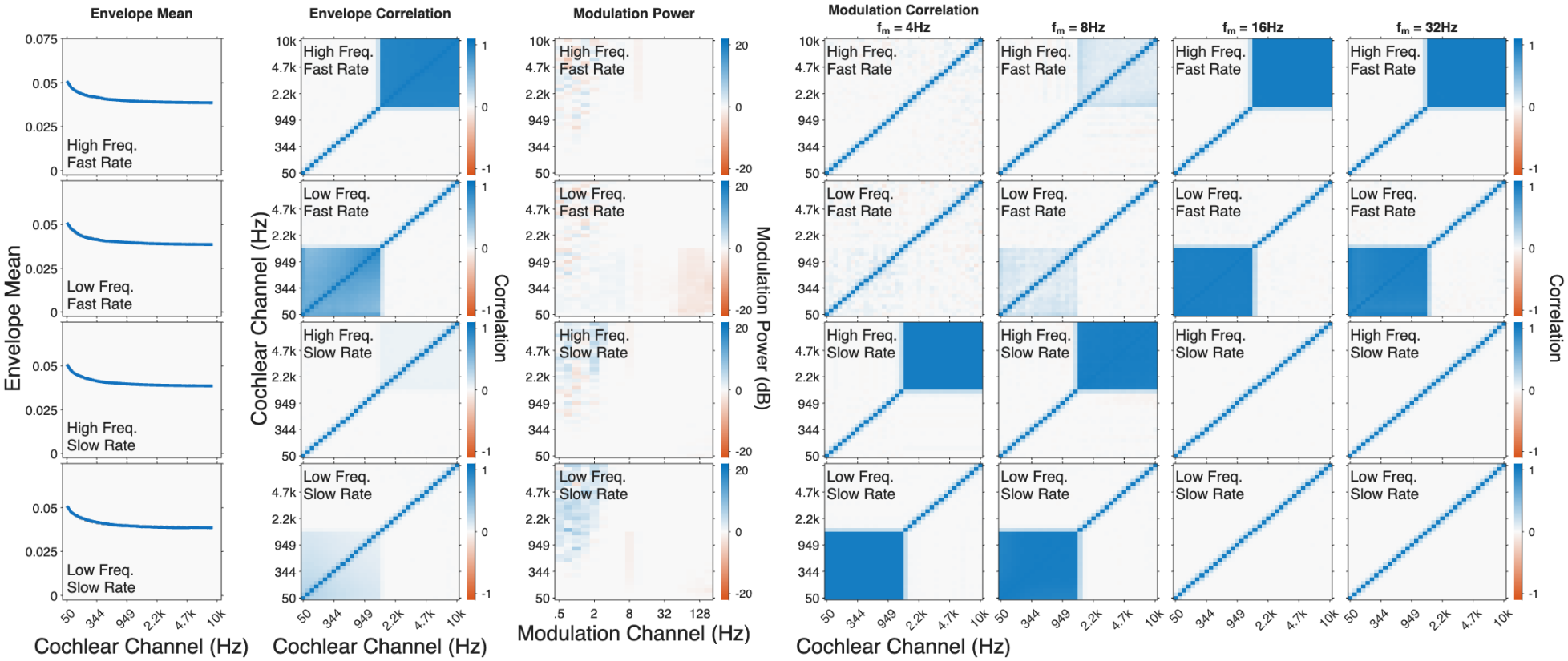
Sound texture statistics for Modulation Correlation statistic class reference signals. The top two rows correspond to the modulation correlation fast high and low bands. The bottom two rows correspond to the modulation correlation slow high and low bands. Note that the envelope correlation statistics class was unconstrained during the synthesis of the modulation correlation statistics class stimuli, and differ between the reference stimuli as they are not independent of the modulation correlation statistics.

**SI Figure 17.**
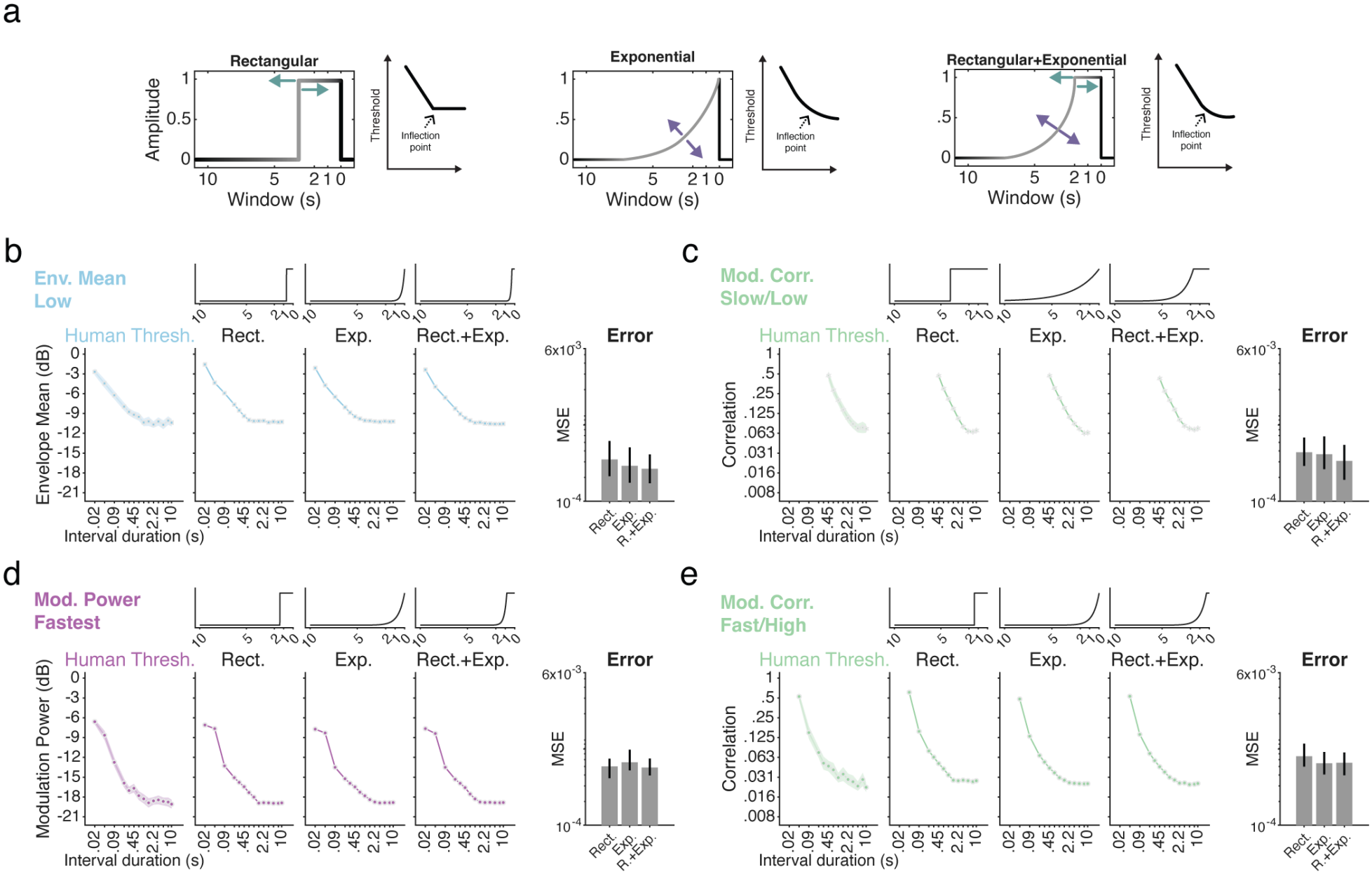
Window shape affects observer model threshold curves. **a)** 3 observer model window shapes were tested: rectangular, exponential, and rectangular + exponential. **b-e)** Human thresholds and model thresholds for the three window shapes for four statistics classes. Shaded region shows 95% confidence intervals on the mean human thresholds. Model threshold curves show the median error computed on held-out split-halves of the data (1,000 splits). Bars show mean held-out error across splits, and error bars show 95% confidence intervals, calculated after subtracting the mean MSE value for each split (akin to within-participant error bars). Panel **(b)** shows results for the Envelope Mean low band. Panel **(c)** shows results for Modulation Correlation fast rate and high band. Panel **(d)** shows Modulation Power fastest rate. Panel **(e)** shows Modulation Correlation slow rate and low band.

**SI Table 1.** 20 real-world texture recordings used to generate reference textures in Experiment 2.

|  |  |
|---|---|
| Motorcycle idling | Bees |
| Summer day in the south | Bathroom sink |
| Shaking coins | Industrial machinery |
| Insects in a swamp | Ship anchor being raised |
| Sparrows – large excited group | Heavy rain falling and dripping |
| Fire – burning room | Teletype |
| Stream near a small waterfall | Bulldozer |
| Fire – forest inferno | Static |
| Metal lathe | Frogs – large group |
| Rain in the woods | Frogs by lake |

**SI Table 2.**
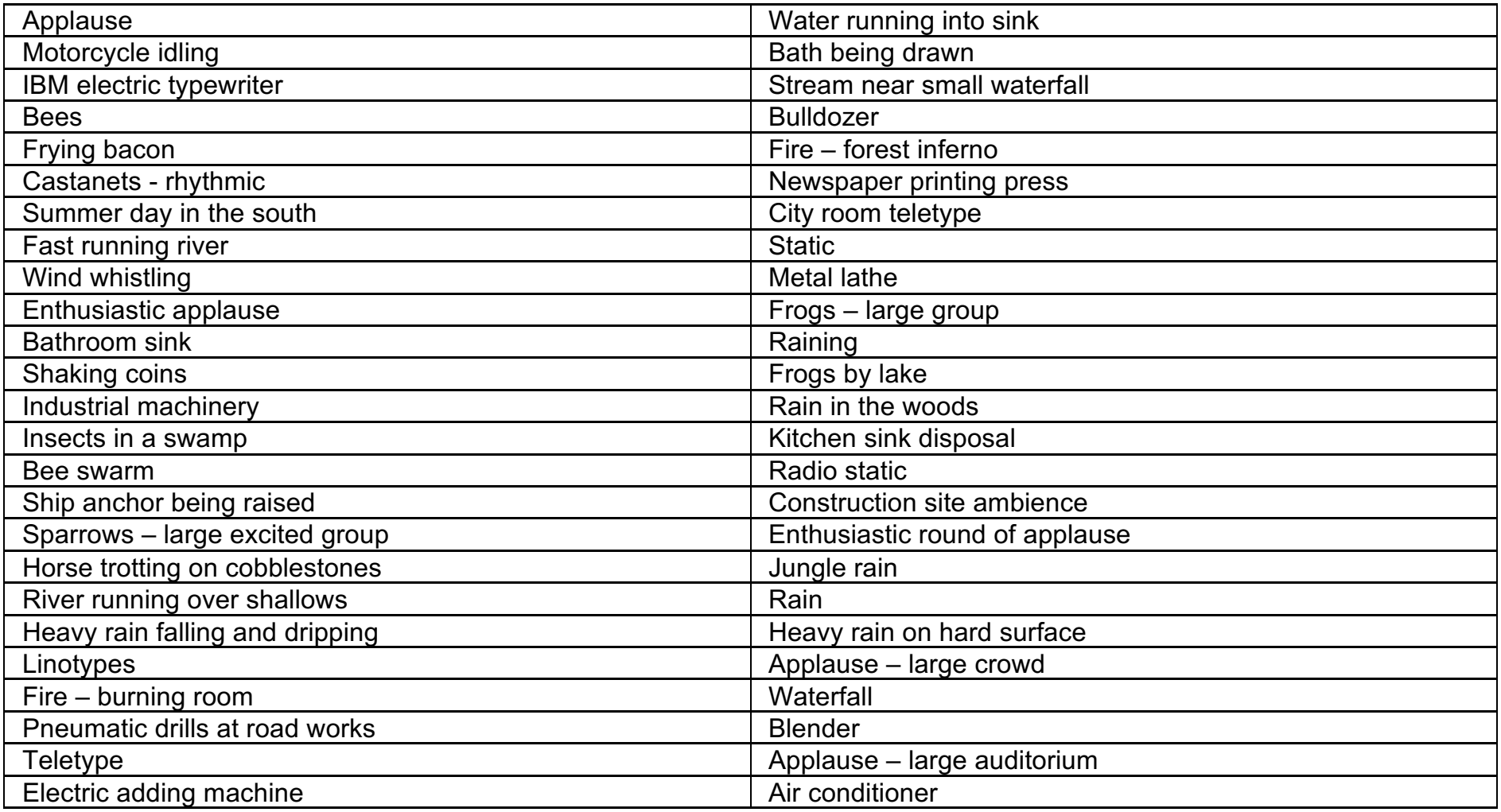
50 real-world texture recordings used to create the noise texture in Experiments 2 and 3.

**SI Table 3.** 20 real-world texture recordings used to generate reference textures in Experiment 3.

| **More variable** | **Less Variable** |
|---|---|
| Water lapping | Crunching cellophane |
| Seaside waves | Waterfall |
| Galloping horses | Mechanical press |
| Shaking paper | Drumroll |
| Crunching glass | Small river |
| Brushing teeth | Frogs |
| Shaking wood | Swamp noises |
| Ocean waves | Applause |
| Raining in woods | Pouring coffee beans |
| Chewing carrot | Heavy rain |

## Notes

### Competing Interest Statement

The authors have declared no competing interest.

### Funding

- U.S. National Science Foundation: BCS-2240406

